# A retrospective test of a digital twin for clonal forecasting under cisplatin

**DOI:** 10.64898/2026.12.26.776920

**Authors:** Bikash Kumar Paul, Sajib Acharjee Dip, Md. Mahmudul Hasan, Rubina Akter, Liqing Zhang

## Abstract

Chemotherapy selects among tumour clones, and forecasting the winner could guide treatment. Data-driven methods fit clone fitness to the tumour’s own time series, but we found no test of clone fitness from a signalling network against clonal dynamics in an unseen tumour. We built a digital twin of triple-negative breast cancer that sets a published signalling network for each clone from its copy number, updates clone selection as counts arrive and simulates a drug holiday, using its Carboplatin node as a cisplatin proxy. We tested the twin retrospectively on three cisplatin-treated patient-derived xenografts (human tumours grown in mice) whose clone labels pool all passages. Settings came from the other two lines, and forecasts were compared with persistence (no change) from the same time point. In 48 combinations of background and copy-number mapping, at least one line always had fewer than three distinct clone scores, and no combination gave a rank correlation above 0.5 in more than one line. Four other network readouts improved neither ranking across lines nor forecasts. The updating twin had a larger error than persistence in all three lines (next-passage total variation distance higher by 0.03 to 0.15) and a better log score only in SA609. At the prior width and overdispersion chosen with the network prior, a prior centred on zero did as well or better. At ten drug-holiday branch points, the twins beat a forecast of no effect in 6 of 40 comparisons (4 at one SA609 branch point) and were worse in 13. Our reconstruction of the source model reproduced 17 of 52 published readouts, no more than chance. In simulations under the twin’s own model, only a prior closely tracking true selection reliably beat a twin without it. A clone-level twin needs a readout that separates and ranks clones within one tumour.

**Author summary:** Tumours are mixtures of clones, and chemotherapy can let one clone take over. We asked whether a published model of signalling in triple-negative breast cancer could forecast which clone wins under cisplatin from each clone’s DNA copy number. We built a digital twin that combines this model with the clone counts measured so far, updates its forecast at each new sample and can simulate a break from the drug. We tested it on three cisplatin-treated tumours grown in mice. Model settings were tuned on two tumours and tested on the third. The clone labels came from published data that also used later samples, so the test looks back in time. In most settings the model gave many clones of one tumour the same score, and no setting ranked the growing clones well in more than one tumour. The twin made larger errors in clone fractions than assuming that the fractions stay the same. Its predicted effects of a drug break were seldom better than predicting no effect. We could not reproduce most published patient outputs of the source model, so its unpublished settings may matter. Clone forecasts should be checked against this no-change forecast from the same time point.

## Introduction

Triple-negative breast cancer (TNBC) is heterogeneous, and chemotherapy remains the backbone of its treatment [1]. Therapy selects among clones, and clones that are rare before treatment can dominate afterwards [2]. In TNBC, resistant genotypes were often present before neoadjuvant chemotherapy and were selected during it [3]. Scaled single-cell genome sequencing now resolves clones by their copy-number profiles [4], and Salehi et al. used it to follow clones of patient-derived xenografts (PDX) over serial passages with and without cisplatin [5]. Evolution-based strategies such as adaptive therapy [6] and evolutionary steering [7] need to know which clones a drug will select. Forecasting evolution is hard in general [8]. The question here is narrower: can the fitness of a clone under a given drug be predicted from the clone’s own genome?

Data-driven methods infer selection from observed data. Williams et al. estimated subclonal selection from bulk variant allele frequencies [9]. The fitClone method fits a Wright-Fisher diffusion to clone fractions over several passages and estimates one selection coefficient per clone [5], so it needs a time series of the tumour being forecast. KafiKang and Skums inferred arm-level fitness landscapes from single-cell copy-number genotypes, without a drug input [10]. Other methods use measured drug responses of the same tumour or its subclones [11,12], forecast a clinical endpoint [13,14] or derive clone fitness from neoantigen quality under immune selection [15]. Held-out tests of such fitness exist [5,15,16], but none derives the drug-specific fitness of a clone from a model of its signalling.

Mechanistic models encode knowledge of signalling as executable rules [17]. They have predicted drug response of cancer cell lines [18], and logical models personalised with the alterations of a sample [19,20] have been checked against dose-response data and drug screens [21,22]. BioModelAnalyzer (BMA) runs qualitative networks with integer-valued nodes [23,24] and can prove that a network settles to one attractor [25]. Victori et al. built a 145-variable BMA model of TNBC signalling, DNA damage and cell fate. They personalised it with mutations and copy number, including clone-level models of one tumour at one time point [26]. Marku et al. followed one leukaemia patient over time with a mechanistic model linked to pharmacokinetics [27]. These models predict the response of a cell line, a bulk sample or one patient, not of each clone over time.

Digital twins aim to join the two routes. Björnsson et al. proposed them as models of individual patients that are treated computationally with many drugs [28]. The National Academies define a digital twin as a model of an individual that is updated with data from its physical counterpart, forecasts outcomes and informs decisions [29]. In oncology, twins calibrate tumour models to each patient’s imaging during treatment [30], and a roadmap exists for the immune system [31]. Brady-Nicholls et al. predicted the evolution of resistance under intermittent androgen deprivation from earlier cycles [32], but with latent cell populations rather than measured clones. A clone-resolved twin would combine mechanistic clone fitness with population dynamics, update both as clone counts arrive and compare treatment schedules such as a drug holiday.

Three things are missing. We found no study that tested whether clone fitness derived from a signalling model forecasts observed clonal dynamics in tumours that the model was not fitted to, or whether it predicts how clone composition differs between continued treatment and a drug holiday. We found few forecasting studies, including of updated twins, that compare with a persistence forecast made at the same time point, so an apparent gain can come from later data rather than a better model. We also found few retrospective studies that check whether their inputs were available at the forecast origin, whether a mechanistic result reflects the model or its software, and whether the model reproduces its own published outputs.

We built a clone-level digital twin of TNBC that forecasts, updates with new counts and compares two treatment schedules (Fig 1). It sets the Victori network for each clone from the clone’s copy number, refits per-clone selection at every new passage and sets the drug input for continued treatment or a drug holiday. We tested it on three cisplatin-treated PDX lines with published clone time series [5,33]. Network parameters and hyperparameters were chosen on two lines and never used the outcomes of the third line, except that all folds shared one grid range. The updating twin uses the earlier counts of the line it forecasts. So every forecast was compared with persistence, the forecast that clone fractions stay as they were at the same time point (the forecast origin). The study makes three contributions.

1. A held-out test of clone fitness derived from a signalling network against clonal time series under chemotherapy, including forecasts of continued-treatment and drug-holiday branches from the same parent passage. It covers 48 combinations of biological background and copy-number mapping and ten branch points.
2. An updating clone-level twin with a network prior and a data-only prior, scored at every forecast origin against persistence from the same origin, together with a known-signal simulation that shows when this benchmark can detect a useful prior under the observed sampling design if clone counts follow the twin’s own model.
3. A set of checks that other clone-forecasting studies can apply (Box 1), including an official-engine check, an audit of when inputs were collected with origin-specific clone profiles, and uncertainty reported for each line. The checks also show where clone differences are lost, test four other readouts and test whether our reconstruction reproduces the published outputs of the source study.

**Fig 1.**
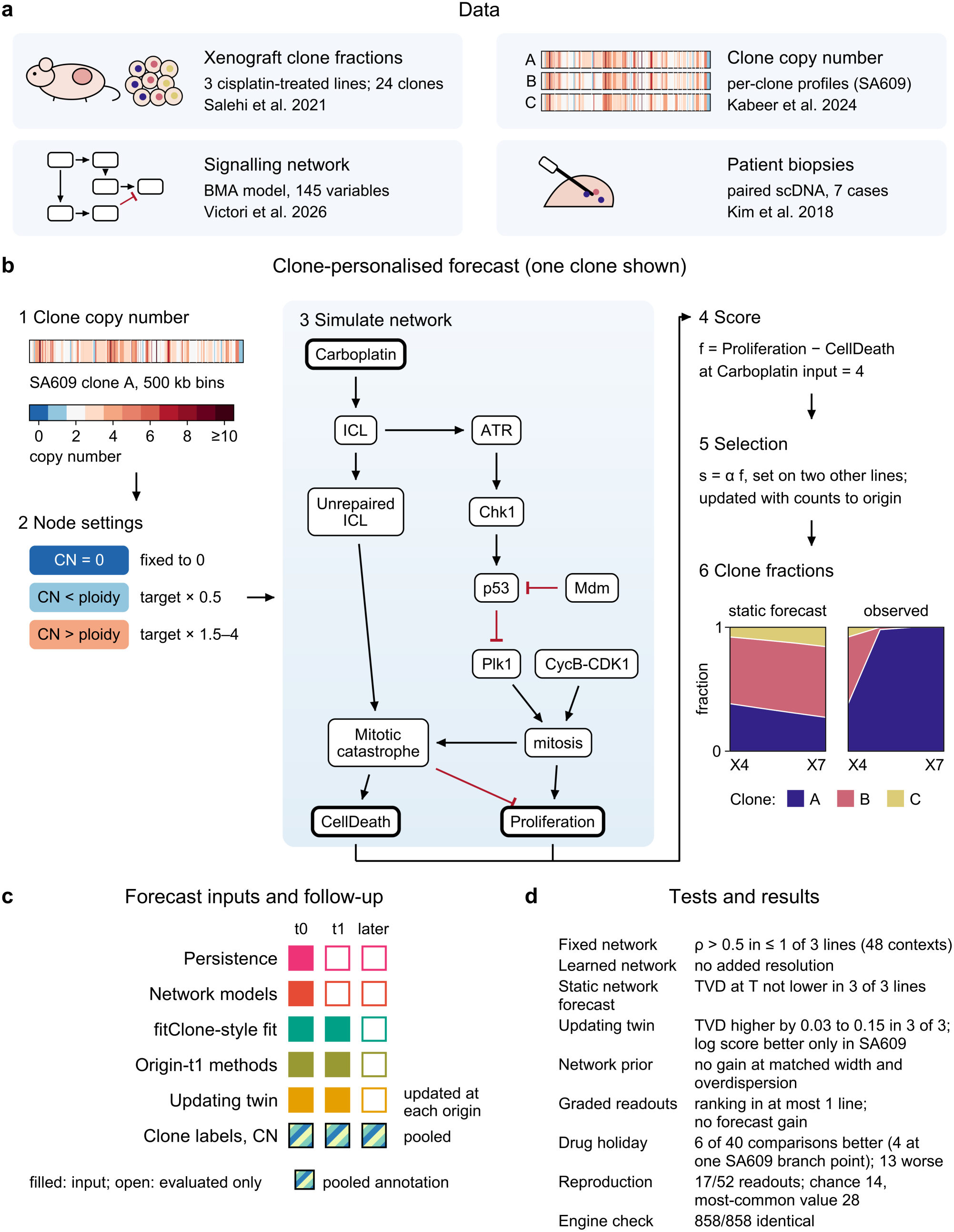
Study overview. (a) Data. (b) Forecast for one clone from copy number through the score to selection. Every drawn edge and its sign match the model file of Victori et al. [26] (arrows, activation; red bars, inhibition). Thick boxes are the drug input and the two readouts. Step 6 shows the static full model from t0, with the SA609 clone colours used in every figure. (c) Information used by each method (filled, input; open, evaluated only; hatched, clone labels and profiles pooled over all passages). (d) Main results. The network-prior row is at matched prior width and overdispersion. CN, copy number; ICL, interstrand crosslink node; Mdm, MDM2 node; scDNA, single-cell DNA sequencing; X4 to X10, passage numbers; Fixed network, the score without fitted parameters; chance, label-permutation mean; ρ, Spearman rank correlation; TVD, total variation distance. Icons were drawn with plotting code.

**Box 1**. **Checks for a clone-level forecast.** (1) Report the number of distinct clone scores per tumour before any correlation. (2) Compare every forecast with persistence from the same origin. (3) Report a composition error and a probabilistic score separately. (4) State when each input (clone labels, profiles, RNA) became available relative to the origin. (5) Check the simulator against the official engine, and the model against its published outputs with a chance level and a most-common-value baseline. (6) Simulate a known signal under the same sampling design.

## Results

Only the first test was fixed before any data were downloaded: the rank correlation of the deposited-background score with observed clone expansion. Analyses added post hoc, outside the planned follow-ups listed in Methods, are marked with an asterisk (*), and S1 Table lists every criterion and when it was set. The three lines are the independent units, so every result is given per line.

### Clone differences are lost inside the network

#### Clone inputs differ but several clones share a profile

We scored the 24 clones with copy-number profiles in the three cisplatin-treated PDX lines of Salehi et al. [5] (labels checked in S1 Fig): SA1035 with 11 clones and treated passages X5 to X8, SA535 with 10 clones and X6 to X10, and SA609 (series “Line 1”) with 3 clones and X4 to X7. The published clone profiles pool cells from all passages and branches. We mapped 102 network genes to 74 nodes (S2 Table), and 29 to 44 nodes were perturbed per clone. Within a line, clones differed on 7 (SA1035), 34 (SA535) and 62 (SA609) nodes and formed 7, 10 and 3 distinct node profiles (Fig 2a and S2 Fig). So the input step already merged four of the 11 SA1035 clones with others. The other clones had distinct inputs. Only 17 of the 102 mapped genes are breast-cancer driver genes in the IntOGen compendium [34,35].

**Fig 2.**
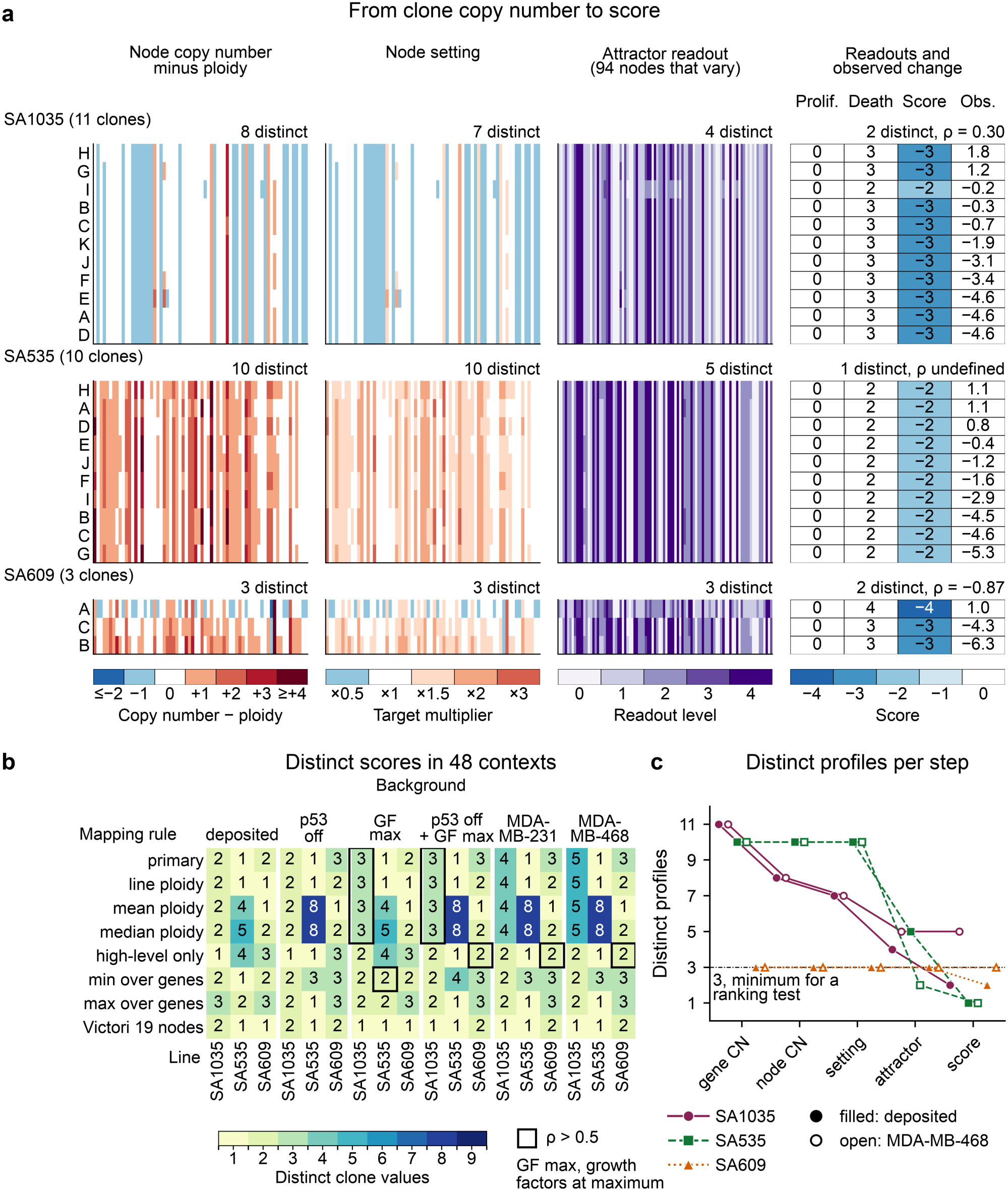
Clone differences in copy number do not reach the score. (a) Clones of each line (rows, sorted by observed change) at four steps in the deposited background with Carboplatin = 4: node copy number (CN) minus clone ploidy for the 68 nodes changed in at least one clone, the node setting (multiplier of the target function), the attractor readout (level 0 to 4) of the 94 nodes that vary between clones, and Proliferation (Prolif.), CellDeath (Death), the score and the observed change (Obs.). (b)* Distinct clone scores for six backgrounds and eight copy-number mapping rules (GF max, growth factors at maximum). Frames mark contexts with ρ > 0.5. (c) Distinct clone profiles at each step in the deposited (filled) and MDA-MB-468 (open) backgrounds, for SA1035 (wine circle), SA535 (green square) and SA609 (vermillion triangle), offset horizontally so that no marker hides another. The dash-dot line marks three distinct values, the minimum for a ranking test.

#### Clone scores tie or fail to rank expansion in every context

The network did not keep these differences. We scored each clone as Proliferation − CellDeath, two qualitative readouts on levels 0 to 4, so the score is not a measured growth rate. The model has no cisplatin node. Its Carboplatin node acts only through DNA crosslinks, so we held it at the top level (Carboplatin = 4) as an ordinal proxy for the cisplatin given to the xenografts (Methods, S3 Table). In the deposited background the score took 2, 1 and 2 distinct values in SA1035, SA535 and SA609. Its Spearman correlation ρ with the observed change, the log change in clone fraction from t0 (the first sampled passage of the treated series) to the last passage T, was 0.30, undefined and −0.87 (Fig 2a, S4 Table). The published fitClone selection coefficients, a secondary endpoint fixed in advance, gave the same ρ values. Treated Proliferation was 0 in all 24 clones. Other ranking metrics and comparators gave the same picture (S3 Fig, S5 Table).

*TP53* is mutated in all three lines, and the deposited growth-factor inputs leave half of the clones unable to proliferate untreated. So we repeated the analysis in six biological backgrounds and eight copy-number mapping rules*, each combination called a context (Fig 2b, S4 Fig, S6 Table). No background let all 24 clones proliferate untreated, so a rule fixed in advance chose the one in which most did: MDA-MB-468 (23 of 24 clones). It sets the node Erbb1 to its maximum and the nodes Erbb2, PTEN, pRB and p53 to 0, although no PDX clone carries an *EGFR* gain. There the score took 5, 1 and 3 distinct values, with ρ = 0.44, undefined and −0.50. In every context at least one line had fewer than three distinct scores, and SA535 clones were all tied in 27 contexts. No context had ρ above 0.5 in more than one line. The 12 context-line pairs with ρ above 0.5 came from only three distinct sets of clone scores, one per line, against 13.7 expected under a within-line permutation that keeps the ties of each context (SA1035 8 against 2.4, SA609 3 against 9.8, S1 Text).

#### Copy-number settings are lost at their own node or at the cell-fate hubs*

We call a copy-number setting silent when it does not change the readout of its own node. Under Carboplatin = 4 in the deposited background, 51% of settings were silent in SA1035, 22% in SA535 and 24% in SA609, mostly through rounding and clamping, and 35%, 94% and 74% in the MDA-MB-468 background (Fig 2a and 2c, S5 Fig, S7 Table). Settings that did change their own node were lost further down, at the cell-fate hubs. SA1035 clones reached 4 distinct attractors over all 145 nodes but gave only 2 distinct scores. As a control, we applied the 38 patient settings of Victori et al. with our reconstruction of their convention (Table 1, S8 Table). They gave 13 distinct treated scores, and 5 with copy number only. So the loss of clone differences is expected, under our reconstruction, when this network is personalised with copy number alone.

**Table 1.** Where clone differences disappear.

| **Step** | **Units** | **Untreated Prolif.** | **Untreated scores** | **Treated Prolif.** | **Treated CellDeath** | **Treated scores** |
|---|---|---|---|---|---|---|
| Deposited background, no copy number | 1 model | 0 | 1 | 0 | 1 | 1 |
| Victori et al. LEAP-008 clone models (reported) | 3 clones | 0–1.5 | 3 | 0 | 2–4 | 2 |
| Victori et al. Table S4 backgrounds (reconstructed) | 38 patients | 0–4 | 11 | 0–2 | 0–4 | 13 |
| Victori et al. Table S4 backgrounds, copy number only | 38 patients | 0–4 | 4 | 0–1 | 0–4 | 5 |
| Primary mapping, SA1035 | 11 clones | 0 | 1 | 0 | 2–3 | 2 |
| Primary mapping, SA535 | 10 clones | 1 | 1 | 0 | 2 | 1 |
| Primary mapping, SA609 | 3 clones | 0–1 | 3 | 0 | 3–4 | 2 |
| Primary mapping in MDA-MB-468 background, SA1035 | 11 clones | 1–3 | 3 | 0.1–0.2 | 2.4–3.4 | 5 |
| Primary mapping in MDA-MB-468 background, SA535 | 10 clones | 4 | 1 | 0.9 | 1.5 | 1 |
| Primary mapping in MDA-MB-468 background, SA609 | 3 clones | 0–4 | 2 | 0–0.9 | 1.5–4 | 3 |

Proliferation and CellDeath are qualitative readouts on levels 0 to 4, given as the mean over attractors. The score is Proliferation − CellDeath. Treated means Carboplatin = 4, except for the clone models of Victori et al. patient LEAP-008, which show their reported values under chemotherapy plus olaparib. The backgrounds of Victori et al. Table S4 were applied with our reconstruction of their convention, in full or with copy number only (Methods). Distinct scores are counted over the units in each row. Values for every Carboplatin level are in S8 Table.

### Network-based forecasts do not beat persistence from the same origin on composition error

#### Static forecasts stay close to persistence or are worse

All forecasts started at t0, which had already received one round of treatment. Because the clone scores were tied, every model that turns them into selection predicted almost no change and stayed close to persistence in SA1035 and SA535 (Table 2, Fig 3a, S9 Table). In SA609 the full model, which adds per-clone RNA state and a fitted noise model to the score (Methods), was worse than persistence. It had 2, 1 and 3 distinct selection coefficients at two decimals (7, 1 and 3 at four). Its total variation distance (TVD) from the observed fractions at T was 0.572, 0.582 and 0.727, against 0.564, 0.582 and 0.617 for persistence (difference in SA609 +0.110, 95% interval 0.092 to 0.126). The learned network (S6 Fig), the CN-only model (Table 2, S7 Fig) and a ridge model (S3 Fig) behaved the same way (other training losses in S8 Fig). Trajectories of all 24 clones are in Fig 3b and S9 Fig.

**Fig 3.**
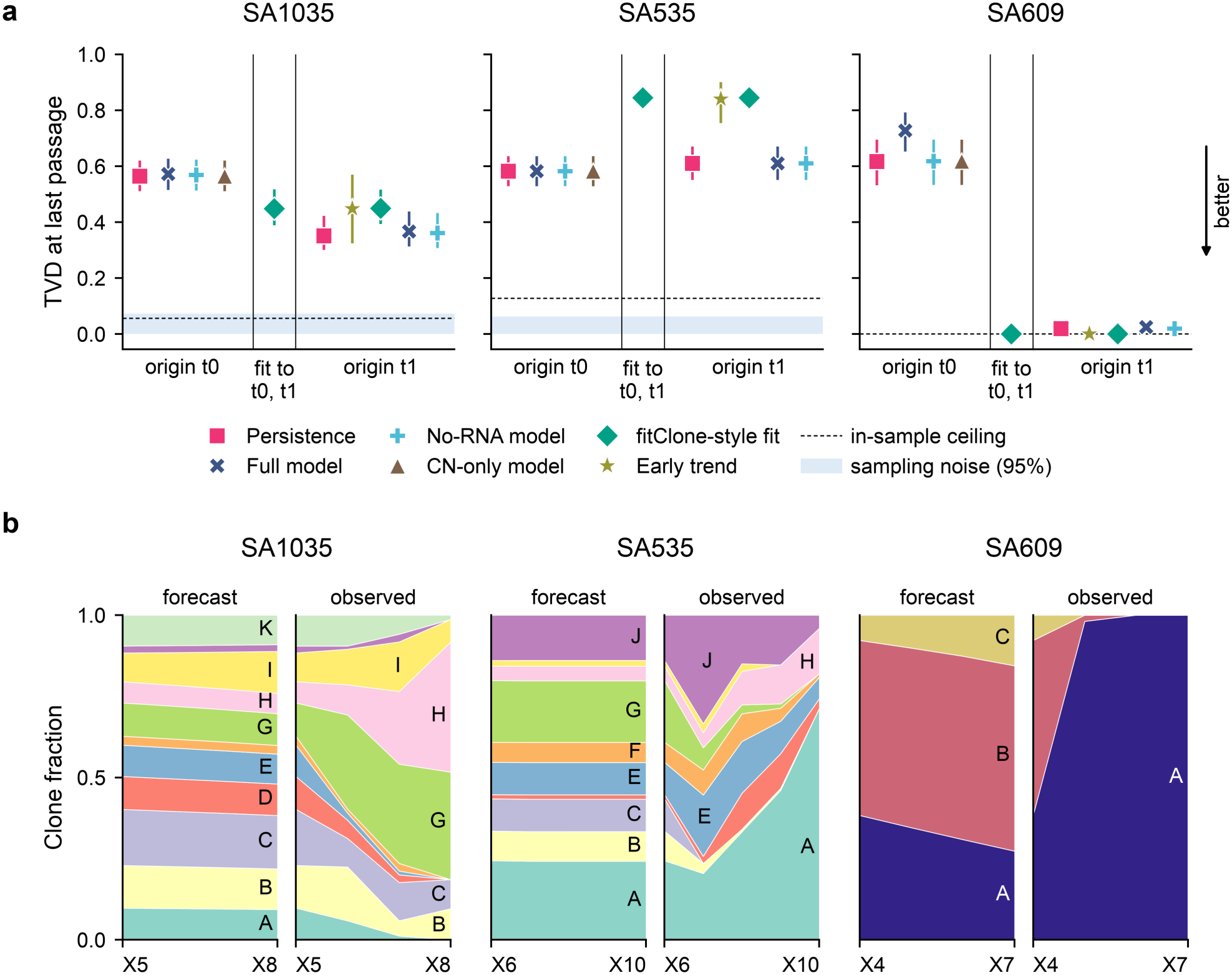
Static forecasts against persistence from the same origin. (a) TVD at the last passage with 95% cell-bootstrap intervals for methods started at t0 and at t1, the second sampled passage. The fitClone-style fit starts at t0 but is fitted to t0 and t1 and has its own column. The early trend* extrapolates the change from t0 to t1. Restarted methods* start from the observed t1 fractions with their saved coefficients. The dashed line is a constant-selection fit to all passages (in-sample ceiling), and the light blue band is the 95th percentile of sampling noise at T (0 in SA609, so no band is drawn there). (b) Forecasts against observed fractions for every line, static full model from t0, stacked by clone, with the clone letter where the band is tall enough to hold it. SA609 clones use the colours of Fig 1, and the colours of the other lines are local to panel b.

**Table 2.** Last-passage clone-composition error by forecast origin.

| **Method** | **SA1035** | **SA535** | **SA609** |
|---|---|---|---|
| **Origin t0** |  |  |  |
| Persistence | 0.564 | 0.582 | 0.617 |
| Full model | 0.572 | 0.582 | 0.727 |
| No-RNA model | 0.569 | 0.582 | 0.618 |
| CN-only model | 0.564 | 0.582 | 0.618 |
| **Origin t1\*** |  |  |  |
| Persistence | 0.350 | 0.610 | 0.019 |
| Early trend<sup>a</sup> | 0.448 | 0.839 | **< 0.001** |
| fitClone-style fit, restarted<sup>a</sup> | 0.449 | 0.844 | **< 0.001** |
| fitClone-style fit, original<sup>a</sup> | 0.448 | 0.845 | **< 0.001** |
| Full model, restarted | 0.367 | 0.610 | 0.025 |
| No-RNA model, restarted | 0.361 | 0.610 | 0.019 |

From t0 no model beat persistence. From t1 only methods fitted to the t1 counts of the held-out line beat it, and only in SA609, where one clone already made up 98.1% of cells at t1. Values are the total variation distance (TVD) between forecast and observed clone fractions at the last passage T (lower is better). Bold marks a TVD below persistence from the same origin. <sup>a</sup> Fitted to the t0 and t1 counts of the held-out line; the original fitClone-style fit starts at t0. The CN-only model had its selection scale tuned to 0. The no-RNA model is the full model without the per-clone RNA effects. From t0 every model named clones C, A and B as the largest at T, and from t1 every model named G, J and A. The observed largest clones were H, A and A. Differences from persistence at full precision are in S9 Table, the number of distinct selection coefficients per line is in S10 Table, and bootstrap intervals for every row are in Fig 3a.

The fitClone-style fit uses the t0 and t1 counts of the held-out line. Its last-passage TVD from t0 (0.448, 0.845 and < 0.001) should therefore be compared with persistence from t1* (0.350, 0.610 and 0.019, Table 2). Every method restarted at t1 was as bad or worse in SA1035 and SA535, and only in SA609, where the eventual winner made up 98.1% of cells at t1, did the restarted fit do better (−0.019, 95% interval −0.032 to −0.008). Persistence from t0 still left room for a better forecaster: its last-passage TVD of 0.56 to 0.62 was far above a constant-selection fit to all passages, a best case (0.056, 0.127 and < 0.001), and above sampling noise at T (95th percentile 0.073, 0.063 and 0, S11 Table). Interval coverage, calibration of the noise model and a pooled rank test are in S10 Fig, S11 Fig, S12 Table and S1 Text.

#### The updating twin is further from the observed composition than persistence*

The updating twin refits per-clone selection at every forecast origin from all counts of the line up to that origin. The prior on selection was centred on the score times a scale α (network-prior twin) or on zero (data-only twin). Prior width τ, α and overdispersion φ were chosen on the two training lines only. From each origin we forecast the next passage and the last passage T. The 10 origins (3, 4 and 3 per line) gave 5, 7 and 5 forecasts per method in SA1035, SA535 and SA609, each scored against persistence from the same origin (Fig 4, Table 3, S13 Table). Table 3 also shows a static twin, which keeps selection at α times the score and is not updated. Results with narrower grids are a sensitivity analysis (S12 Fig).

**Fig 4.**
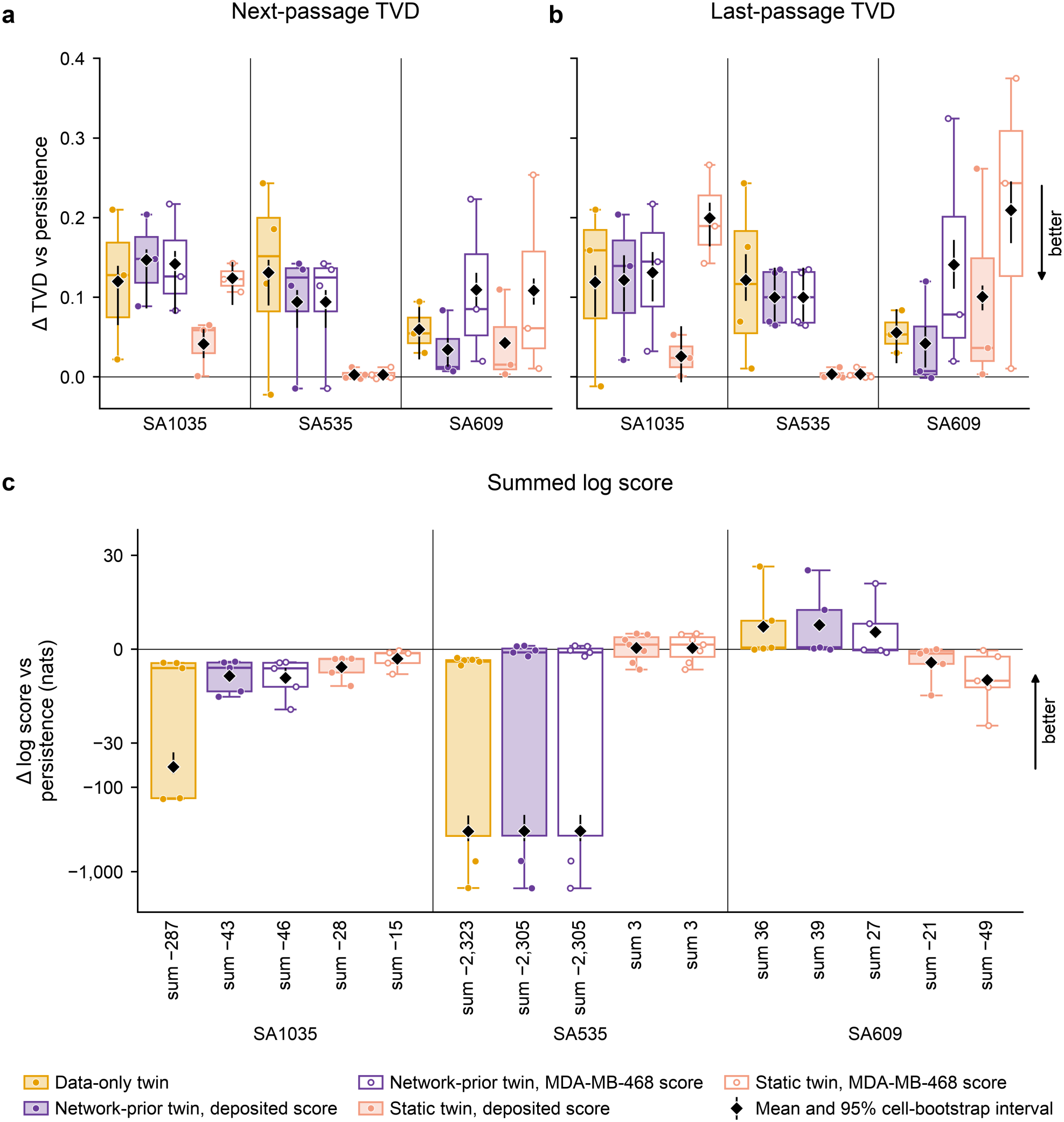
Paired differences between the updating twin and persistence from the same origin*. Each forecast is paired with persistence from the same origin and target. (a, b) TVD of each forecast of the next passage (a) and of the last passage T (b) minus that of persistence; negative values are better. (c) Log score of the observed counts of each forecast minus that of persistence, in nats; positive values are better, and the summed difference is printed under each box. Boxes show the median and quartiles of the per-forecast differences, whiskers the range, and dots single forecasts (3, 4 and 3 per method in SA1035, SA535 and SA609 in a and b; 5, 7 and 5 in c). Black diamonds and bars are the mean difference with its 95% cell-bootstrap interval (twin refitted); in c the mean is per forecast, the summed difference divided by the number of forecasts. The axis of c is linear between −30 and 30 nats and logarithmic beyond. Arrows to the right of the plot mark the better direction. Intervals include cell sampling only, not variation between passages and mice (Methods). Orange is the data-only twin, purple the network-prior twin and salmon the static twin; filled boxes and dots use the deposited score and white boxes with open dots the MDA-MB-468 score.

**Table 3.**
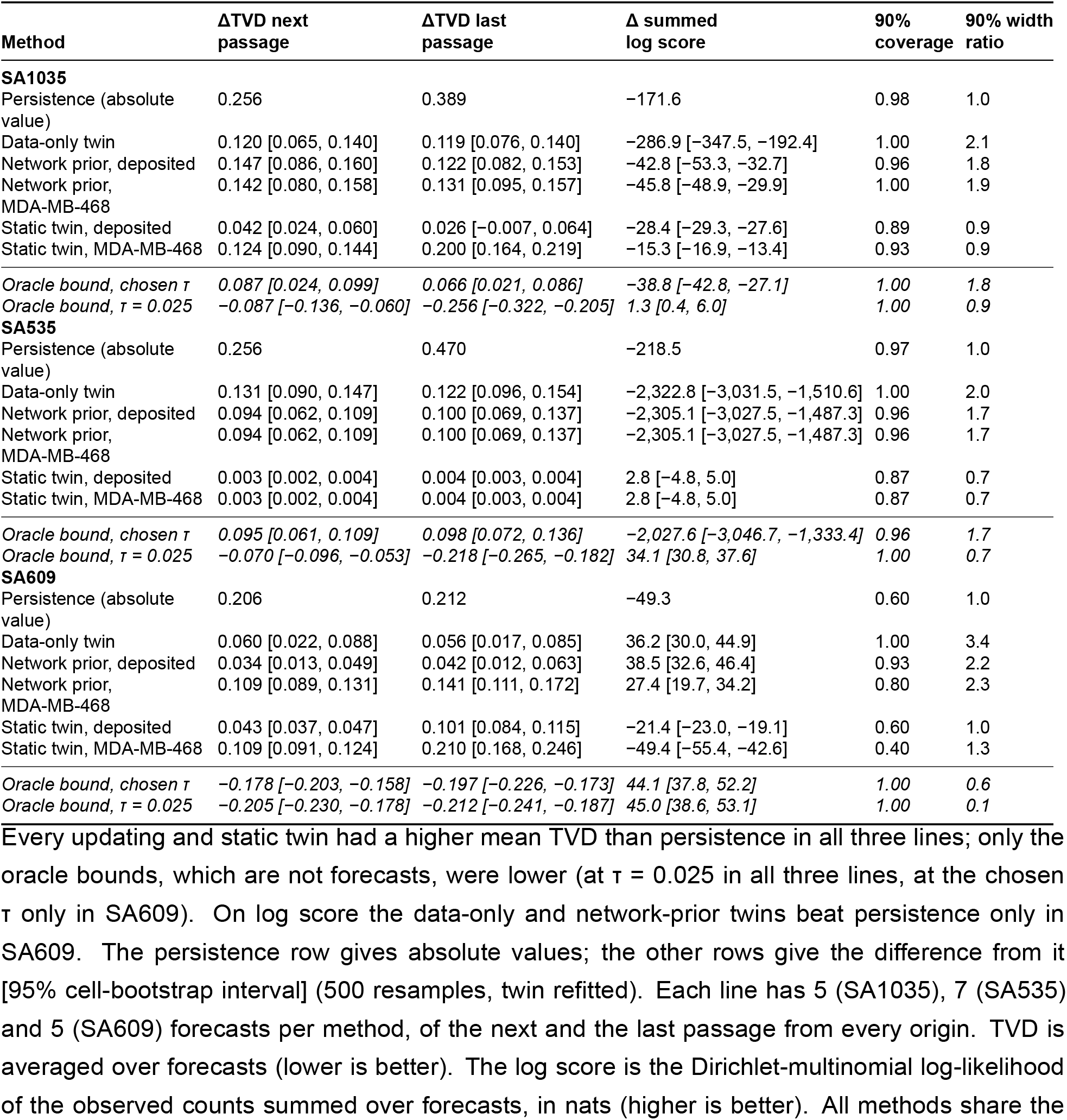
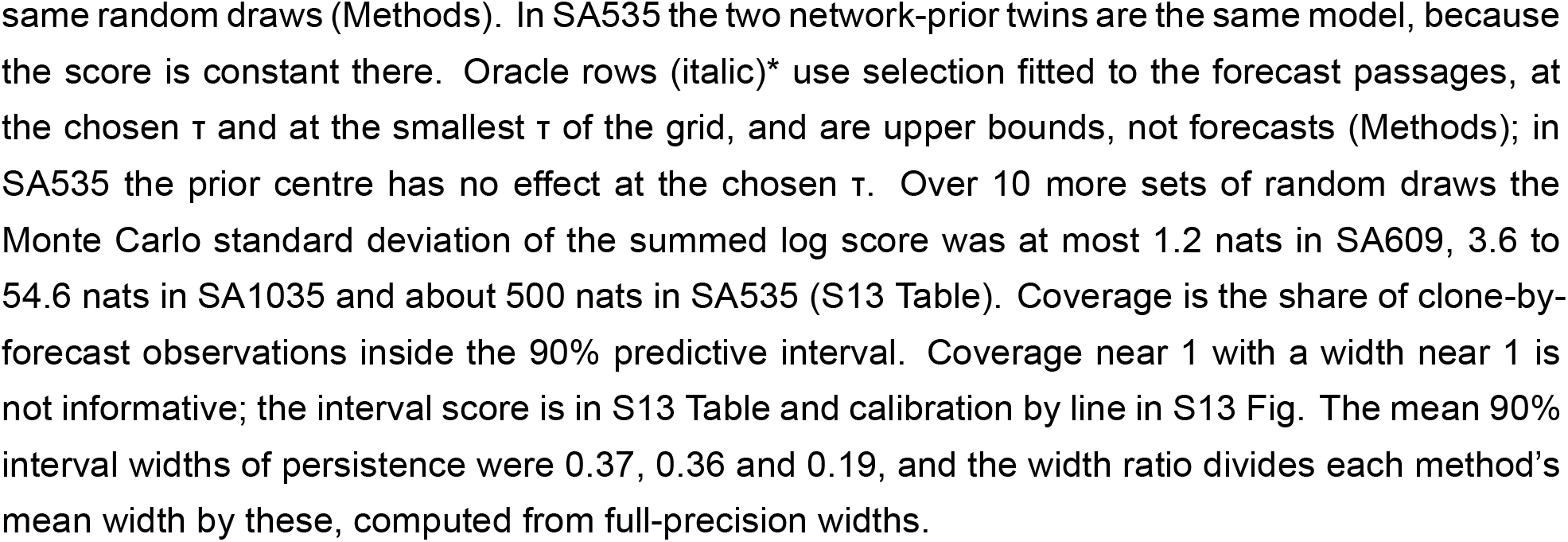
Updating twin against persistence from the same origin* (main analysis, wide grids).

The updating twin was further from the observed composition than persistence in every line. Its mean next-passage TVD was higher by 0.12 to 0.15 in SA1035, 0.09 to 0.13 in SA535 and 0.03 to 0.11 in SA609, and every 95% interval excluded zero (Fig 4a and 4b). The data-only twin was also worse than persistence (+0.060 to +0.131). The hyperparameters were chosen by log score, which rewards a wide predictive spread, but when τ, φ and α were chosen by the mean TVD on the training lines*, no updating twin had a lower next-passage TVD than persistence in any line, and seven of the nine line and twin pairs (eight distinct twins) were still worse (S13 Table). As a bound that is not a forecast*, we also centred the prior on the selection of a constant-selection fit to all treated passages of the line (α = 1, with the τ and φ of the deposited-score twin). At this prior width the oracle-prior twin still had a higher next-passage TVD than persistence in SA1035 (+0.087, +0.024 to +0.099) and a lower one in SA609 (−0.178, −0.203 to −0.158; Table 3). In SA535 the chosen τ (204.8) leaves the prior centre without effect, so the bound says nothing there (+0.095, +0.061 to +0.109). With the smallest prior width of the grid (τ = 0.025)*, the oracle-prior twin beat persistence in all three lines (−0.087, −0.136 to −0.060; −0.070, −0.096 to −0.053; −0.205, −0.230 to −0.178; both intervals below zero). This tight oracle uses selection fitted to the passages it forecasts, the information behind the in-sample ceiling of Fig 3a, so it is an upper bound that no forecast can reach. It shows that the form of the trend model does not stop a forecast from beating persistence; what was missing was knowledge of selection at the origin, which neither the score nor 1 to 4 passages supplied.

On log score (the log-probability of the observed counts in natural-log units, nats, higher is better) the updating twins beat persistence in SA609 by 27.4 to 38.5 nats, almost all of it from the first origin, and lost in SA1035 by 42.8 to 286.9 nats and in SA535 by 2,305.1 to 2,322.8 nats (Fig 4c). The SA535 loss came from the first origin, where one passage cannot pin down selection and forecasts put almost no probability on clones seen later. There the training lines chose the widest prior width, τ = 204.8, on a flat stretch of their criterion (within 0.14 nats of τ = 6.4). With the narrower grids the SA535 difference from persistence was −4.9 nats (95% interval −15.2 to +2.3) when φ started at 10, and the twins lost 2.1 to 25.3 nats when φ started at 0.1 (S13 Table).

### Network-prior gains vanish at matched settings and other readouts do not help*

By the rule fixed in advance (S1 Table), the deposited-score prior beat the data-only twin in two ways. Its summed log score was higher in SA1035 (+244.1 nats, 95% interval +148.6 to +299.9) and SA609 (+2.3, +0.9 to +4.8), but the SA609 gain was not clear by the two-interval rule of Methods (basic interval −0.2 to +3.8). Its next-passage TVD was lower in SA535 (−0.037, −0.049 to −0.019) and SA609 (−0.025, −0.044 to −0.005). It was worse on TVD in SA1035 (+0.027, +0.006 to +0.034) (S13 Table). In SA535 the log-score difference was unclear (+17.7, percentile interval −35.1 to +28.7, basic interval +6.8 to +70.6), and the MDA-MB-468 prior was worse than the data-only twin in SA609 on both measures. These gains came from the settings chosen with each prior, not from the score: the two twins differed in τ in SA1035 (3.2 against 25.6), in φ in SA535 (10 against 3, where the score is constant) and in both in SA609. The chosen α was negative when SA1035 or SA535 was held out (−4 and −2 for the deposited score) and positive when SA609 was held out (0.5). In SA609 the opposite sign would have raised the plug-in log score (the log score at the fitted point estimate) over a prior centred on zero by 21 nats (deposited score) and 40 nats (MDA-MB-468 score), which matches the network ranking the eventual winner last. With τ and φ fixed at the values chosen with the network prior, a prior centred on zero scored as well or better on the held-out line in all six fold and score pairs. In SA535 the chosen τ was the largest grid value, where the centre of the prior has no effect, so this test says nothing for the two SA535 network-prior twins.

Proliferation and CellDeath saturate, so before computing any held-out result we fixed four other readouts and a rule that chose one per fold on the training lines (Methods): a graded cell-fate score from a relaxed network without rounding (R1), the DNA-damage burden (R2), death commitment (R3) and proliferation-pathway activity (R4). They added little resolution (Fig 5a). Across both backgrounds they took at most 5 distinct values in SA1035 and 3 in SA609, and in SA535 only two readouts were not constant. The strongest association was the DNA-damage burden in SA1035 in the MDA-MB-468 background (ρ = 0.67, Fig 5b), and no readout had ρ above 0.5 in a second line (S14 Table).

**Fig 5.**
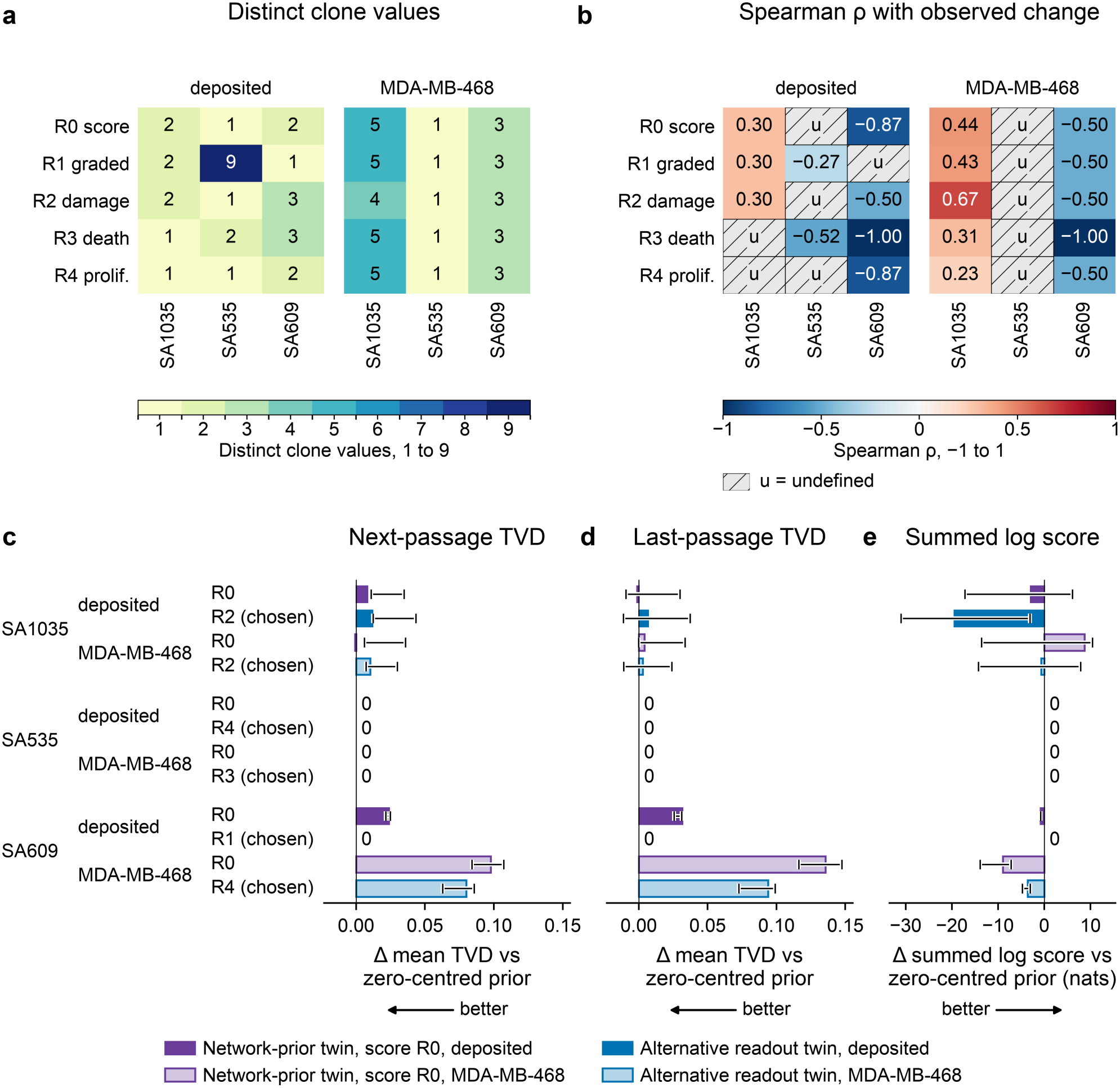
Graded and upstream network readouts*. (a) Distinct clone values per line for the original score R0 (Proliferation − CellDeath) and four readouts fixed before scoring: graded cell-fate score of the relaxed network (R1), DNA-damage burden (R2), death commitment (R3) and proliferation-pathway activity (R4), in the deposited and MDA-MB-468 backgrounds. (b) Spearman ρ between each readout and the observed change from t0 to T (u, undefined because the readout is constant; hatched). (c to e) Updating twin with the original score or with the readout chosen on the two training lines, minus a twin with a prior centred on zero at the same prior width and overdispersion, for the mean TVD of next-passage (c) and last-passage (d) forecasts and the summed log score in nats (e). Whiskers are 95% cell-bootstrap percentile intervals (500 resamples, twin refitted); basic intervals are in S13 Table. A printed 0 marks a readout that is constant within the line, where both priors are identical. Purple bars use the original score R0 and blue bars the readout chosen on the training lines (named on each row); full-colour bars use the deposited and light bars the MDA-MB-468 background. Arrows mark the better direction.

Forecasts did not improve either (Fig 5c to 5e, Table 4). Compared with a prior centred on zero at the same τ, φ and origins, neither the original score nor the chosen readout lowered the next-passage TVD or raised the log score with both intervals excluding zero (Methods) in any line. In 3 of the 6 line and background pairs the chosen readout was constant on the held-out line, so its prior equalled the zero-centred prior. In SA609 the network prior raised the TVD in both backgrounds (next passage +0.024 and +0.098 for the original score). In SA1035 the only clear difference was a lower log score with the chosen readout in the deposited background (−19.5 nats, −31.0 to −3.1; basic interval −35.9 to −8.0). In the MDA-MB-468 background the chosen readout raised the next-passage TVD (+0.010, 0.007 to 0.030), but its basic interval (−0.009 to +0.013) included zero (Table 4; basic intervals in S13 Table). By the rule fixed in advance, the other readouts improved neither clone separation nor forecasts.

**Table 4.**
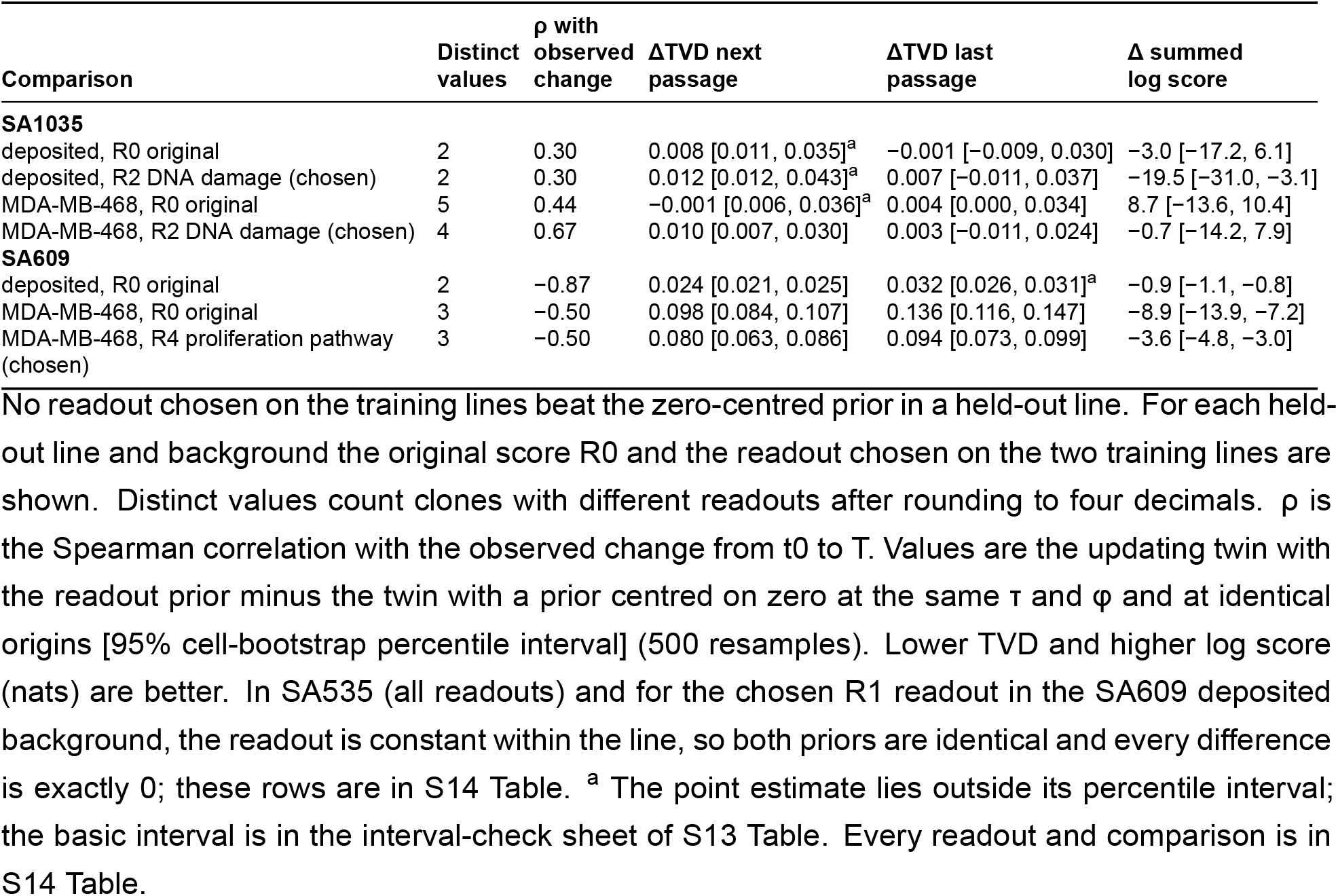
Original and alternative network readouts at matched prior width and overdispersion*.

| **Comparison** | **Distinct values** | **ρ with observed change** | **ΔTVD next passage** | **ΔTVD last passage** | **Δ summed log score** |
|---|---|---|---|---|---|
| **SA1035** |  |  |  |  |  |
| deposited, R0 original | 2 | 0.30 | 0.008 [0.011, 0.035]<sup>a</sup> | −0.001 [−0.009, 0.030] | −3.0 [−17.2, 6.1] |
| deposited, R2 DNA damage (chosen) | 2 | 0.30 | 0.012 [0.012, 0.043]<sup>a</sup> | 0.007 [−0.011, 0.037] | −19.5 [−31.0, −3.1] |
| MDA-MB-468, R0 original | 5 | 0.44 | −0.001 [0.006, 0.036]<sup>a</sup> | 0.004 [0.000, 0.034] | 8.7 [−13.6, 10.4] |
| MDA-MB-468, R2 DNA damage (chosen) | 4 | 0.67 | 0.010 [0.007, 0.030] | 0.003 [−0.011, 0.024] | −0.7 [−14.2, 7.9] |
| **SA609** |  |  |  |  |  |
| deposited, R0 original | 2 | −0.87 | 0.024 [0.021, 0.025] | 0.032 [0.026, 0.031]<sup>a</sup> | −0.9 [−1.1, −0.8] |
| MDA-MB-468, R0 original | 3 | −0.50 | 0.098 [0.084, 0.107] | 0.136 [0.116, 0.147] | −8.9 [−13.9, −7.2] |
| MDA-MB-468, R4 proliferation pathway (chosen) | 3 | −0.50 | 0.080 [0.063, 0.086] | 0.094 [0.073, 0.099] | −3.6 [−4.8, −3.0] |

No readout chosen on the training lines beat the zero-centred prior in a held-out line. For each held-out line and background the original score R0 and the readout chosen on the two training lines are shown. Distinct values count clones with different readouts after rounding to four decimals. ρ is the Spearman correlation with the observed change from t0 to T. Values are the updating twin with the readout prior minus the twin with a prior centred on zero at the same τ and φ and at identical origins [95% cell-bootstrap percentile interval] (500 resamples). Lower TVD and higher log score (nats) are better. In SA535 (all readouts) and for the chosen R1 readout in the SA609 deposited background, the readout is constant within the line, so both priors are identical and every difference is exactly 0; these rows are in S14 Table. ^a^ The point estimate lies outside its percentile interval; the basic interval is in the interval-check sheet of S13 Table. Every readout and comparison is in S14 Table.

### Holiday forecasts seldom beat a forecast of no contrast*

Several treated passages were split into two children: one continued cisplatin and one started a drug holiday. We call each split a branch point. From the parent, we forecast both children with the Carboplatin input at 4 for continued treatment and 0 for the holiday, using settings chosen on the other two lines (Fig 6, Table 5, S15 Table and S16 Table). There were 3, 4 and 3 branch points in SA1035, SA535 and SA609, so the test is small.

**Fig 6.**
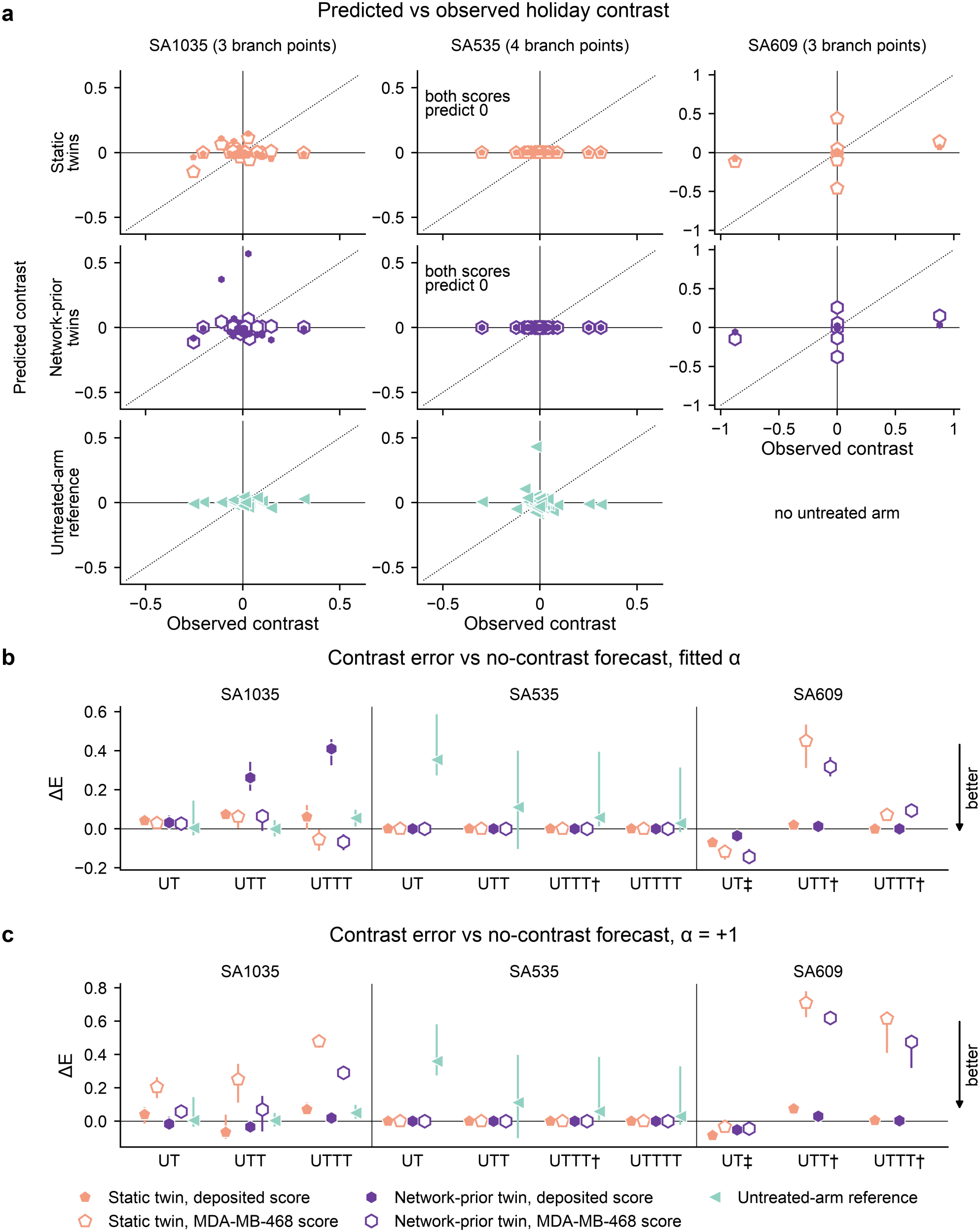
Forecasts of the holiday contrast at drug-holiday branch points*. (a) Predicted against observed holiday contrast (defined in Table 5), one point per clone and branch point, for the static twins (top), the network-prior twins (middle) and the untreated-arm reference (bottom). Where both backgrounds give the same value, the filled marker sits inside the open one. The dotted line is identity. (b, c) For each branch point, the contrast error of each method minus that of a forecast of no contrast, with 95% cell-bootstrap intervals, with the network scale α chosen on the training lines (b) or fixed at +1, the network’s own direction (c). Negative values are better; intervals narrower than the marker are hidden by it. † observed contrast within the 95th percentile of the cell-sampling noise floor. ‡ observed contrast above the 95th percentile of the passage-level noise floor at every tested φ (SA609 UT). Intervals and the cell-sampling floor include cell sampling only, not variation between passages and mice (Methods). Branch points are labelled by the treatment history of the parent (U untreated, T treated passage). Persistence and the data-only twin predict no contrast and lie at zero. The untreated-arm reference is available for SA1035 and SA535 only.

**Table 5.**
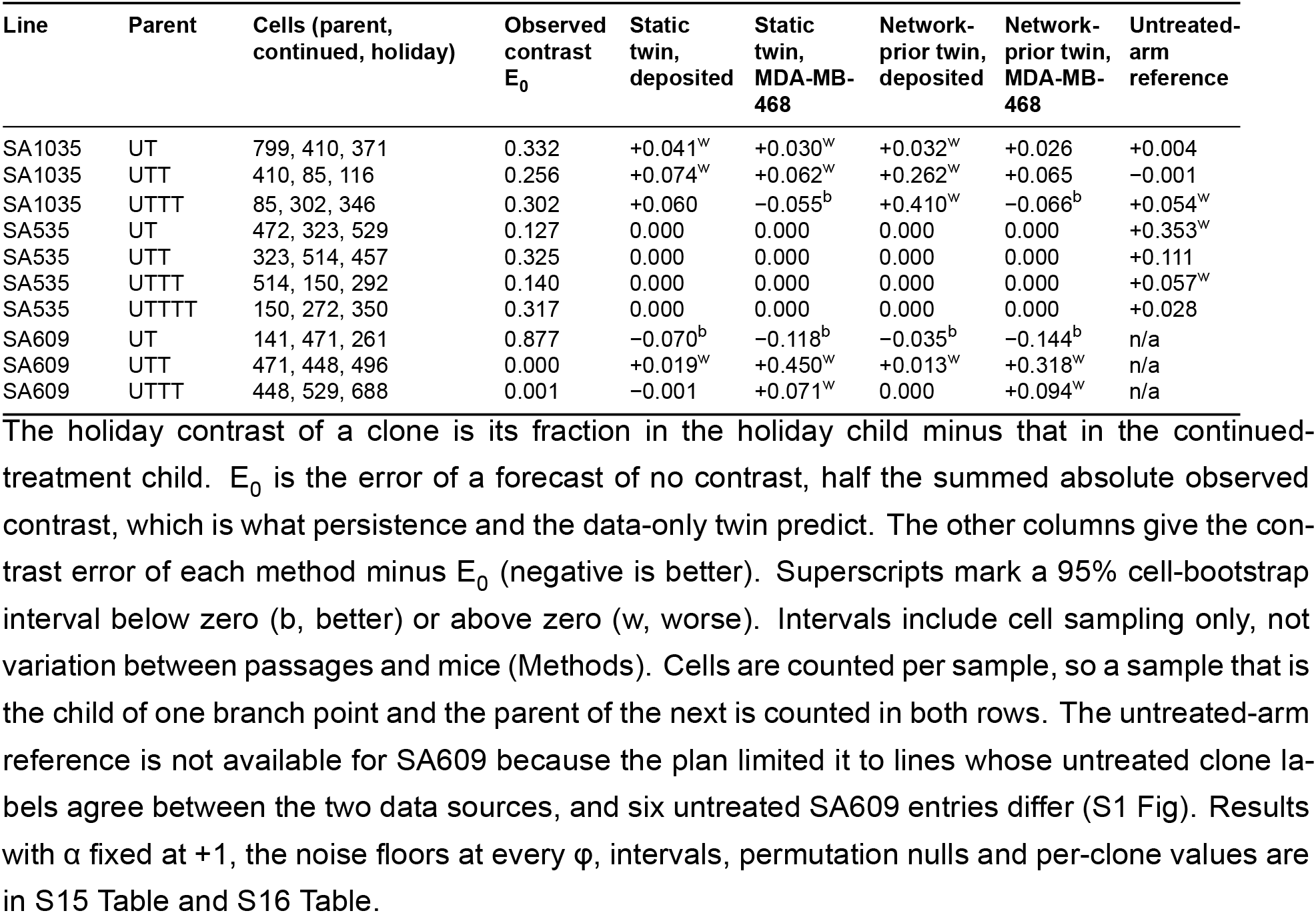
Forecasts of the holiday contrast at each branch point*.

| **Line** | **Parent** | **Cells (parent, continued, holiday)** | **Observed contrast E<sub>0</sub>** | **Static twin, deposited** | **Static twin, MDA-MB-468** | **Network-prior twin, deposited** | **Network-prior twin, MDA-MB-468** | **Untreated-arm reference** |
|---|---|---|---|---|---|---|---|---|
| SA1035 | UT | 799, 410, 371 | 0.332 | +0.041<sup>w</sup> | +0.030<sup>w</sup> | +0.032<sup>w</sup> | +0.026 | +0.004 |
| SA1035 | UTT | 410, 85, 116 | 0.256 | +0.074<sup>w</sup> | +0.062<sup>w</sup> | +0.262<sup>w</sup> | +0.065 | −0.001 |
| SA1035 | UTTT | 85, 302, 346 | 0.302 | +0.060 | −0.055<sup>b</sup> | +0.410<sup>w</sup> | −0.066<sup>b</sup> | +0.054<sup>w</sup> |
| SA535 | UT | 472, 323, 529 | 0.127 | 0.000 | 0.000 | 0.000 | 0.000 | +0.353<sup>w</sup> |
| SA535 | UTT | 323, 514, 457 | 0.325 | 0.000 | 0.000 | 0.000 | 0.000 | +0.111 |
| SA535 | UTTT | 514, 150, 292 | 0.140 | 0.000 | 0.000 | 0.000 | 0.000 | +0.057<sup>w</sup> |
| SA535 | UTTTT | 150, 272, 350 | 0.317 | 0.000 | 0.000 | 0.000 | 0.000 | +0.028 |
| SA609 | UT | 141, 471, 261 | 0.877 | −0.070<sup>b</sup> | −0.118<sup>b</sup> | −0.035<sup>b</sup> | −0.144<sup>b</sup> | n/a |
| SA609 | UTT | 471, 448, 496 | 0.000 | +0.019<sup>w</sup> | +0.450<sup>w</sup> | +0.013<sup>w</sup> | +0.318<sup>w</sup> | n/a |
| SA609 | UTTT | 448, 529, 688 | 0.001 | −0.001 | +0.071<sup>w</sup> | 0.000 | +0.094<sup>w</sup> | n/a |

The holiday contrast of a clone is its fraction in the holiday child minus that in the continued-treatment child. E<sub>0</sub> is the error of a forecast of no contrast, half the summed absolute observed contrast, which is what persistence and the data-only twin predict. The other columns give the contrast error of each method minus E<sub>0</sub> (negative is better). Superscripts mark a 95% cell-bootstrap interval below zero (b, better) or above zero (w, worse). Intervals include cell sampling only, not variation between passages and mice (Methods). Cells are counted per sample, so a sample that is the child of one branch point and the parent of the next is counted in both rows. The untreated-arm reference is not available for SA609 because the plan limited it to lines whose untreated clone labels agree between the two data sources, and six untreated SA609 entries differ (S1 Fig). Results with α fixed at +1, the noise floors at every φ, intervals, permutation nulls and per-clone values are in S15 Table and S16 Table.

The holiday contrast of a clone is its fraction in the holiday child minus its fraction in the continued child, and the contrast error is half the summed absolute difference between predicted and observed contrasts. Persistence and the data-only twin forecast no contrast. To see which observed contrasts exceed noise, we resampled both children from their pooled counts. Seven branch points exceeded the 95th percentile of this cell-sampling floor. But counts vary more than cell sampling implies, and one series per arm cannot say by how much. So we also drew both children from a Dirichlet-multinomial with concentration φ (a larger φ means less extra noise), which we call the passage-level floor*. With the persistence φ chosen by log score (3 in two folds, 10 in the third), every SA1035 and SA535 contrast lay below the median of its null, so this φ overstates passage noise for these data. One branch point was above the floor with that φ and at φ = 10 and 30. There were 5 at φ = 100, and 6 at φ = 300 and at the φ fitted to the residuals of a constant-selection fit to all treated passages (268 in SA1035 and 112 in SA535, and not bounded in SA609, where that fit was almost exact; S16 Table). At φ = 3 the SA609 UTTT branch point also exceeded a floor of zero (observed contrast 0.001). The fitted φ overstates noise if selection is not constant. Only the SA609 branch point with parent UT (U untreated, T treated passage) stayed above the floor at every φ (observed contrast 0.877).

At that branch point all four network twins (static and network-prior, each with the deposited and the MDA-MB-468 score) beat a forecast of no contrast (−0.035 to −0.144), also with α fixed at +1, the network’s own direction (Fig 6b and 6c). This happened because, in the deposited background, clone A, the eventual winner, had the lowest possible score (Proliferation 0, CellDeath 4) with and without the drug, while clones B and C lost about one level under Carboplatin (S4 Table), so any positive α predicts relatively more clone A under continued treatment. In the MDA-MB-468 background clone A also stayed at −4, while clones B and C fell from +4 untreated to −1.25 and −0.55 under Carboplatin (S6 Table), so the two MDA-MB-468 twins predicted a much larger shift towards clone A and made the largest errors at SA609 UTT (+0.450 and +0.318). The twins made the same prediction at the two later SA609 branch points, where both children were clone A and the observed contrast was near zero (0.000 and 0.001), and there they were worse in 6 of 8 comparisons. At the seven branch points above the cell-sampling floor the twins were better than no contrast in 6 of 28 comparisons, 4 of them at SA609 UT, and worse in 7. The six branch points above the passage-level floor at the fitted φ are these seven without SA535 UT, where every twin predicted no contrast, so the counts there are the same (6 better and 7 worse of 24). With α fixed at +1 they were better in 4, all at that branch point, and worse in 7. Over the seven SA1035 and SA535 branch points, where it is available, the untreated-arm reference (selection fitted to the untreated series of the same line, Methods) was worse in 3 and never better (Table 5). Every SA535 clone had the same treated and untreated score, so the network predicted no contrast there. Counts for every floor are in S16 Table and S1 Text.

### A known-signal simulation under the twin’s own model shows what this design can detect*

A negative benchmark is informative only if it could have detected a useful prior. So we simulated clone counts with known selection in three lines that copy the passage times, clone numbers, starting fractions and cell totals of SA1035, SA535 and SA609, and ran the forecasting procedure of the main analysis on them without change (Fig 7, S14 Fig, S17 Table). True selection had the size that the data-only twin estimated on the real lines. Each prior score had a set correlation r with true selection. A gain is detected when the 95% interval of the mean paired difference excludes zero and reliable in a single data set when the prior is better in at least 80% of replicates (rules fixed in advance).

**Fig 7.**
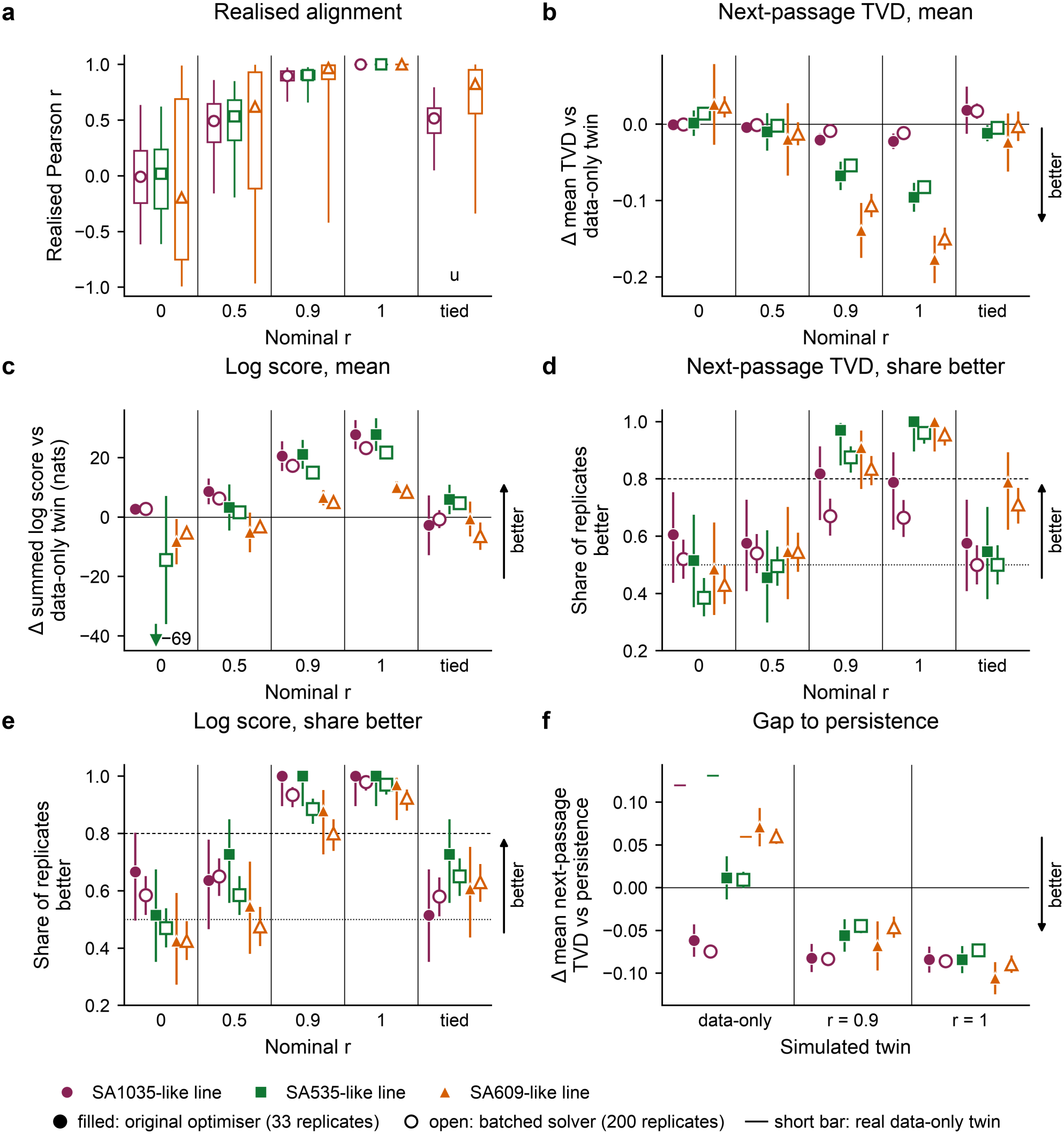
A known-signal simulation of the updating-twin benchmark*. Each prior score correlates with true selection at a nominal r. “Tied” coarsens the r = 0.9 score to the group sizes of the real deposited-background scores. Lines are coded by colour and shape (wine circle, green square and vermillion triangle for the SA1035-like, SA535-like and SA609-like lines). Filled markers use the original optimiser (33 replicates) and open markers the batched solver (200 replicates). (a) Realised within-line Pearson correlation of each prior score with true selection over the 200 batched-solver replicates (marker median, box interquartile range, line 95% range; u, undefined because the score is constant). (b, c) Mean paired difference between the updating twin with that prior and the data-only twin in next-passage TVD (b, negative is better) and summed log score (c, positive is better), with 95% intervals of the mean over replicates. In c, the SA535-like original-optimiser mean at r = 0 (−69 nats, 95% interval −199 to 61) lies below the axis and is shown as an arrow with its value. (d, e) Share of replicates in which the prior was better, with Wilson 95% intervals. The dashed line marks the 80% rule for a reliable gain in a single data set and the dotted line 50%. (f) Mean next-passage TVD of the simulated data-only, r = 0.9 and r = 1 twins minus that of persistence from the same origin, with 95% intervals; short bars mark the real data-only twin minus persistence.

A prior with nominal r = 0.9 had a median realised within-line Pearson correlation of 0.90, 0.91 and 0.97 with true selection (Fig 7a). With the original optimiser, which the plan made primary because the faster batched solver did not meet the planned equivalence rule (S2 Text), an r = 0.9 prior lowered the next-passage TVD by 0.021, 0.068 and 0.139 and raised the log score by 20.5, 21.1 and 6.5 nats over 33 replicates (Fig 7b and 7c). It was better on TVD in 82%, 97% and 91% of replicates and on the log score in 100%, 100% and 88% (Fig 7d and 7e). The batched solver, run on 200 replicates as an approximation, gave smaller gains (0.009, 0.054 and 0.106, better in 67%, 88% and 84%). On the replicates run with both solvers, the two solvers agreed on every detected gain (interval of the mean excluding zero). The two solvers differed on reliability only in the SA1035-like design (original optimiser 82%, 27 of 33, Wilson 95% interval 66% to 91%; batched solver 67%). There the original-optimiser share was one replicate above the 80% rule, fell to 79% (27 of 34) if the one incomplete replicate is counted as not better, and a perfect prior (r = 1) reached 79%. So with the original optimiser a single data set shows the r = 0.9 gain reliably in the SA535-like and SA609-like designs and only at the edge of the 80% rule in the SA1035-like design. With the batched solver it does so in the SA535-like and SA609-like designs. A prior with r = 0.5 did not change TVD detectably in any line. On log score, priors with r = 0 and r = 0.5 gained a few nats in the SA1035-like design (+2.7 and +8.6, Fig 7c), but in fewer than 80% of replicates. So, as on the real lines, a prior can gain through the prior width and overdispersion chosen with it rather than through its score. A tied prior shaped like the real deposited-background scores gave no reliable gain. With the original optimiser it was better only in the SA535-like line, on next-passage TVD (−0.012, −0.022 to −0.001, better in 55% of replicates) and log score (+6.0 nats, 1.0 to 10.9, 73%), and it was not detectably different in the SA1035-like line (+0.018, −0.012 to +0.049). Ties mattered mainly because they lower the alignment of the score with selection (S15 Fig, S18 Table). With r = 0.9 a gain was also detected on at least one metric in every line at half and twice the selection strength, with other cell totals and overdispersion, and under two misspecified generators (S14 Fig).

Against persistence from the same origin, r = 0.9 lowered the mean next-passage TVD by 0.082, 0.056 and 0.068 with the original optimiser (Fig 7f), in 91%, 82% and 88% of replicates (S17 Table). But the simulated data-only twin was better than persistence by 0.062 in the SA1035-like line and close to it in the SA535-like line (+0.011), whereas the real data-only twin was worse by 0.120 and 0.131. So the real SA1035 and SA535 lines depart from the simulated design. In those two designs the simulated gain of an r = 0.9 prior over the data-only twin (0.021 and 0.068) is smaller than the real gap of the data-only twin to persistence.

### Software and input-timing checks do not change the result but the source outputs are not reproduced

#### Our simulator matches the official BMA engine

The official BMA engine reached the same attractor as our simulator from all 64 starting states in all 858 conditions we compared, 609 of them added post hoc* (S19 Table). The stability proof stabilised in 145 of the 201 conditions of the source specification table (Victori et al. Table S3) and in 44 of the 48 conditions of the PDX clones. Where the proof did not stabilise, it could still bound the readout node to one value. Where it gave a single readout (170 of 201 and 47 of 48) this equalled ours, and in the other 31 and 1 our readout lay inside the proof’s range. So our simulator follows BMA semantics, but this does not show that the score measures clonal growth.

#### Our reconstruction of the source model reproduces most specification rows but not its published patient readouts*

We tried to reproduce published outputs of Victori et al. (S16 Fig, S17 Fig, S20 Table, S21 Table and S22 Table). With our reconstruction of their patient settings, the best of eight encodings, chosen after seeing the matches, matched 17 of 52 baseline readouts. This was not above the 13.3 to 14.1 matches of outputs shuffled between patients (one-sided p = 0.14) and was below the 21.7 matches expected from the published value frequencies and the 28 of a predictor that always gives the most common published value. Their specification table was reproduced in 136 of 201 rows. Rows that set the platinum input were reproduced least often: 7 of 19 rows that set the Carboplatin node and 7 of 17 rows with the PARTNER trial chemotherapy input, against 122 of 165 other rows. Without the numeric settings behind their personalised models, we cannot tell whether the gap lies in our reconstruction or in the deposited model.

#### Origin-restricted rosters and profiles do not change the result*

The published clone labels pool cells over all passages and branches: 61%, 79% and 85% of labelled cells came from passages after t0, and SA609 clone A, the eventual winner, has no assigned cell before t0 (S18 Fig, S23 Table). Held-out outcomes entered no fitted step (S24 Table, S25 Table, S26 Table). Every scored clone had at least one cell at t0, so restricting the roster to clones seen by each origin changed nothing under a 1-cell rule. Under a 10-cell rule only SA535 clone D at X6 left the roster, which raised the SA535 summed log scores of the updating twins by 380 to 394 nats (with the same random draws as the main analysis) and changed their next-passage TVD by at most 0.003 (S27 Table). Forecasts from the untreated parent passage and profiles rebuilt from the cells sampled up to each origin gave the same picture (S19 Fig, S28 Table, S29 Table). Every forecast result is therefore conditional on the published, retrospective clone annotations. Pooled labels help every forecast that uses them, persistence included. They can only raise the rank correlations with observed change, so they cannot explain the negative ranking result. Their effect on the gap to persistence is not known.

## Discussion

We asked whether a clone-level digital twin built on a published signalling network can forecast which clone takes over under cisplatin, and how a drug holiday changes that. In three TNBC xenograft lines the twin did not forecast either outcome better than simple references, apart from a log-score gain in SA609, the line with three clones, and a few holiday comparisons, most at one SA609 branch point. No context ranked clone expansion in more than one line, and the number of context-line pairs with ρ above 0.5 was close to chance. Updating forecasts had a higher TVD than persistence from the same origin in all three lines. The twins beat a forecast of no holiday contrast in 6 of 40 comparisons, 4 of them at one SA609 branch point where the winner already had the lowest possible score in the deposited background, and were worse in 13. Our twin meets three parts of the National Academies definition (it is specific to one tumour, is updated with its data and forecasts outcomes of two schedules) but not the decision loop.

The first gap was a held-out test of network-derived clone fitness against clonal time series. The tied scores come from this model and from how we encoded copy number. They do not show that mechanistic models in general must fail. Copy number is an indirect proxy for protein activity, and only 17 of the 102 mapped genes are breast-cancer drivers, so even copy-number changes that pass through the network may carry little fitness effect. The network gave SA609 clone A, the eventual winner, the lowest score both untreated and under Carboplatin. Salehi et al. found that cisplatin-resistant clones arose from lineages with low fitness before treatment [5], so the network may capture this cost but not the gain under the drug. In the deposited background the untreated score had ρ = 0.5 with the observed change in the untreated SA609 series of Salehi et al. (whose labels differ from the copy-number source in six entries, S1 Fig), the only line where it was defined, and with three clones this cannot be tested; in the MDA-MB-468 background it was −0.01 in SA1035 and 0.0 in SA609 (S28 Table).

The second gap was the lack of same-origin baselines for updating forecasts. The data-only twin was also worse than persistence on TVD in all three lines with the wide grids, so the TVD failure comes from estimating selection from 1 to 4 passages with a wide or misplaced prior, not from the form of the trend model. With a tight prior centred on in-sample selection, which no forecast can know, the same model beat persistence in every line. With tied scores, the network prior can only move all clones together, and at the same prior width and overdispersion a prior centred on zero did as well or better. The log score favoured the twin only in SA609 and penalised it heavily in SA535, where the penalty reflects a flat grid edge and one small clone at the first origin, not the network, and is itself uncertain by several hundred nats. So the metric and origin decide whether a twin looks useful. Twins updated from liquid biopsies [14] or imaging [30] face the same test.

The known-signal simulation shows what this benchmark can see. A prior with a correlation of 0.9 with true selection beat the data-only twin on next-passage TVD in a single data set in 82% to 97% of replicates (the SA1035-like value one replicate above the 80% rule, and 79% if the incomplete replicate is counted as not better; 67% to 88% with the approximate batched solver), and tied or weakly aligned priors gave no reliable gain. So, against the data-only twin, a null result here means that the scores did not separate clones and track their fitness closely. Against persistence it may also reflect how little 1 to 4 passages say about selection: in SA1035 even an in-sample oracle prior lost to persistence at the chosen prior width, and only a tight prior at in-sample selection, an upper bound no forecast can reach, beat persistence in every line. It does not show that no mechanistic prior could help.

The drug-holiday comparison is closest to the use a digital twin is meant for, because it asks for an outcome that was not observed under the same condition. Here the network predicted no contrast in SA535, where every clone had the same treated and untreated score. Over the seven branch points above cell-sampling noise alone, it beat predicting none in 6 of 28 comparisons, 4 of them at SA609 UT, and lost in 7 with the fitted α, and beat it in 4 and lost in 7 in its own direction. At the two later SA609 branch points, where both children were clone A, the network predicted a contrast that did not occur. The untreated-arm reference, a data-driven holiday forecast, never beat a forecast of no contrast, so one parent passage may not carry enough information for any method.

The third gap was the lack of audits of software, source outputs and input timing. The official engine reproduced every simulated attractor, so the ties are not a software error. Our reconstruction matched at best 17 of 52 published baseline readouts, no more than chance and below a predictor that always gives the most common published value (28 of 52). So our results describe this reconstruction, not the source model as its authors ran it. The clone labels and profiles pooled cells from after every forecast origin, so the test is retrospective and, if anything, favours the label-based forecasts, persistence included.

The study has limitations. There are three treated lines. SA609, with three clones, carries the only log-score gain over persistence, the only holiday branch point where all four twins beat no contrast and the strongest rank correlation of the primary analysis, which was negative (−0.87). The rows that set the Carboplatin node, the drug input of every forecast, were the least reproduced part of the source specification (7 of 19, with 6 at the opposite level). A screen of public data found no independent cohort with openly downloadable clone-level copy number and serial clone counts under therapy (S30 Table). In SA609 the 90% intervals of the static full model from t0 covered none of the 9 clone-by-passage observations (three clones at X5 to X7) and those of persistence 1 of 9 (S12 Table). Two training lines are too few to learn how forecast spread differs between lines. An exploratory test on patients treated with a different regimen had one evaluable patient (S3 Text, S20 Fig, S21 Fig, S31 Table, S32 Table and S33 Table). Most analyses were planned after earlier outcomes were known (Methods).

Digital twins are proposed as tools to choose and adapt cancer treatment [28,29], and evolution-based schedules depend on knowing which clones a drug will select [6,7]. A mechanistic clone-level twin first needs a readout that separates clones within one tumour and ranks them by fitness. It then needs to beat persistence from the same origin at every update, on a stated metric, with clone definitions available at that origin. Box 1 lists these checks. Graded fate nodes, a calibration of input levels to drug exposure, the personalisation settings of the source study and independent lineages with treatment and holiday arms are the natural next steps.

## Methods

### Study design and analysis plan

The analysis plan and its amendments were recorded with dates in a version-controlled repository before each set of analyses was run. The plan was not registered. S2 Text gives the date and commit hash of every section and marks notes written after a run. The criteria of the primary test were fixed before any data were downloaded. The learned network, the full model, the comparators, the patient analysis and the engine check were each planned before any of their own results. The first three were planned after the primary outcome was known. The full model was also planned after the observed clone fractions were known. All other analyses were added post hoc. They are marked with an asterisk (*) and listed with their dates in S1 Table. For the alternative readouts and the origin-specific profiles, the choices were fixed before any held-out result was computed. Two post hoc changes altered a headline result: the wide grids replaced the narrower grids as the main analysis, and a passage-level floor was added to the holiday test. Both versions of each are reported (S12 Fig, S13 Table and S16 Table).

### Data sources

Clone cell counts per passage came from Supplementary Table 2 of Salehi et al. [5] and are identical to the copy in the Kabeer et al. repository (github.com/molonc/drug_resistant_material, commit 76efbc5). We used the series “TNBC-SA1035 Rx”, “TNBC-SA535 Rx” and “TNBC-SA609 Rx Line 1” and the matching untreated series, and filled absent clones with zero. SA609 clone D was excluded because it had no copy-number profile (4 of 145 cells at X4 and none later). t0 is the first sampled passage of each treated series, and its specimen had already received one treated passage. Per-clone median copy number in 500 kb bins (hg19), per-cell copy-number states for SA1035 and SA535 and cell-to-clone tables came from the same repository [33]. Single-cell RNA data came from the t0 library of each treated series with clonealign assignments [36]. The network was Data S1 of Victori et al. [26] in BMA JSON format with 145 variables and 281 relationships. Driver genes came from the IntOGen compendium release of 2024 [34,35]. Sources, versions and SHA-256 checksums are in S34 Table.

### Network simulation and copy-number mapping

We reimplemented the semantics of BMA qualitative networks [23,24] in Python from the BMA source code, with synchronous updates (S4 Text). Each condition was simulated from 64 initial states until a state repeated, and the readout of a node was the mean over the attractor states, averaged over the 64 runs. The model has no cisplatin node, so cisplatin was represented by the Carboplatin node (range 0 to 4). This internal node takes the larger of the two PARTNER trial chemotherapy inputs, and its only target is the interstrand crosslink node, which also receives the cyclophosphamide input. We replaced its target function by a constant, so its own inputs were ignored: 4 in the primary analysis and 0 to 4 in the dose sweep. The levels are ordinal and were not matched to dose, exposure or the xenograft treatment schedule (S3 Table).

We mapped 102 genes to 74 network nodes before inspecting clone copy number (S2 Table). Gene copy number was the median over overlapping bins, and node copy number the median over the genes of the node. With clone ploidy P the modal integer copy number, a node with copy number (CN) 0 was fixed to 0, a node with 0 < CN < P had its target function multiplied by 0.5, and a node with CN > P had it multiplied by the amplification factors of Victori et al. (1.5, 2, 3 or 4). A setting was silent if it did not change the readout of its own node relative to the same background without copy-number settings.

### Biological contexts and mapping variants

Backgrounds override the copy-number setting of the same node in every clone. They were the deposited background, p53 off, growth factors at maximum, p53 off with growth factors at maximum, and the MDA-MB-231 and MDA-MB-468 settings of Victori et al. Table S3. A rule fixed before any outcome was computed took, in the order MDA-MB-231, MDA-MB-468, p53 off with growth factors at maximum and p53 off, the first background in which every clone proliferates untreated, or else the one with the most such clones. No background met the first condition, and MDA-MB-468 had the most (23 of 24). Mapping variants changed the reference ploidy, kept only deep losses and high-level gains, took the minimum or maximum over the genes of a node or kept only the 19 nodes that Victori et al. perturbed by copy number (Victori 19-node mapping). The grid null permuted the observed changes over clones within each line and kept each context’s ties (S4 Text). Contexts share sets of clone scores, so this null treats them as more independent than they are.

### Alternative readouts

Four readouts were fixed before any held-out result was computed. Each used the primary mapping and Carboplatin = 4 in the deposited and MDA-MB-468 backgrounds and was centred within line. R1 was Proliferation − CellDeath of the relaxed network with the published wiring, which has no rounding. R2 was minus the summed readouts of the unrepaired-damage nodes, R3 minus those of the apoptosis and mitotic-catastrophe nodes, and R4 the sum of the proliferation-pathway nodes (node lists in S4 Text). In each fold and background the readout and its τ, φ and α were chosen jointly on the two training lines by the criterion of the updating twin. On the held-out line the chosen readout and the original score were each compared at identical origins with a prior centred on zero at the same τ and φ. We fixed in advance that resolution improves if the chosen readout has at least min(3, K) distinct values, with K the number of clones of the line, and more than the original score in two of three lines. Forecasting improves if the matched comparison favours it with an interval excluding zero on next-passage TVD or log score in two of three lines and is worse in none.

### Model variants and parameter estimation

The learned network gave each of the 281 edges a weight trained with a pairwise ranking loss on two lines, with Adam [37] in PyTorch [38]. The full model added per-clone RNA effects from the t0 library and a Wright-Fisher noise model calibrated by approximate Bayesian computation (ABC) [39] on the training lines. Settings, priors, the split table and the leakage checks are in S4 Text.

### Updating twin

At origin k the fraction of clone c at passage t was p_c_(t) ∝ exp(b_c_ + s_c_ (t − t_k_)), and the counts of every passage up to k followed a Dirichlet-multinomial distribution with total N_t_ and concentration φ p(t). Selection s_c_ is per passage, which assumes passages of similar length; passage durations were not available to us. Priors were b_c_ ∼ N(log(1/K), 3²) and s_c_ ∼ N(μ_c_, τ²), with μ_c_ = α times the centred score of the deposited or the MDA-MB-468 background for the network prior and μ_c_ = 0 for the data-only prior. We drew 1,000 samples from a Laplace approximation at the posterior mode to form the posterior predictive distribution at the target passage. τ, φ and α were chosen on the two training lines by the summed log score of all their rolling-origin forecasts. Grids were extended at their edges, and τ was capped at 204.8, where the training log score was flat, so τ was not identified there (S13 Table, S4 Text). The grid range was shared across folds, and the wide grids became the main analysis after the narrower-grid results were known; both are reported. The narrower grids had τ up to 1.6, φ from 10 and |α| up to 1, and a second version used the same narrower τ and α grids with φ from 0.1. As a check*, τ, φ and α were also chosen by the mean TVD of the training-line forecasts at the fitted point estimate. Persistence had its own φ, chosen in the same way. The static twin used the α and φ of the updating twin and kept selection at α times the score. TVD used the posterior mean fractions, and every log score is finite (S4 Text). At each origin and resample all methods used the same random draws, so identical models give identical forecasts. For 95% intervals of line-level differences we resampled the counts of every passage 500 times and refitted the twin at the chosen hyperparameters. To separate the score from the prior width, we compared on the held-out line the log score at the fitted point estimate (plug-in log score) at the chosen τ, φ and α with that at α = 0 and at −α. As a bound*, an oracle-prior twin centred its prior on the centred selection of the constant-selection fit to all treated passages of the held-out line, with α = 1 and the φ of the deposited-score twin, at its chosen τ and at τ = 0.025, the smallest grid value; it uses the outcomes it forecasts and is not a forecast.

### Drug-holiday forecast

Branch points were treated parent samples with a continued-treatment child and a drug-holiday child at the next passage, identified from the treatment strings of the Kabeer et al. library tables (for example UTT and UTU from UT). Counts came from the cell-to-clone tables for SA1035 and SA535 (cisplatin branches only) and from Supplementary Table 2 of Salehi et al. for SA609 (S4 Text). Persistence forecast the parent composition for both arms. The static and updating twins used the score at Carboplatin 4 for continued treatment and 0 for the holiday (formulas in S4 Text), so the data-only twin predicted no holiday contrast. The untreated-arm reference used the selection fitted with the data-only prior to the untreated series of the same line. Hyperparameters were those of the fold that held out the line, and in a second analysis α was fixed at +1. The contrast error was E = ½ Σ_c_ |predicted − observed contrast| over clones with cells in the parent or a child, and a forecast of no contrast has E_0_ = ½ Σ_c_ |observed contrast|. We report E − E_0_ per branch point with 500 cell bootstraps. A comparison was better or worse when this percentile interval lay below or above zero, tied by construction when every predicted contrast was zero, and unclear otherwise. When the basic interval must agree as well, the twins were better in 5 and worse in 12 of the 40 comparisons (6 and 13 with the percentile interval alone), and the untreated-arm reference was worse in 2 of 7 (S16 Table). For the cell-sampling floor, both children were resampled 2,000 times from their pooled counts with their own cell totals. For the passage-level floor*, they were drawn 2,000 times from a Dirichlet-multinomial with the pooled composition as mean and concentration φ: the persistence φ of the fold, φ = 3, 10, 30, 100 and 300, and the φ that maximised the Dirichlet-multinomial likelihood of the counts of every treated passage after the first, given the constant-selection fit to all treated passages of the line. A branch point was above a floor when its E_0_ exceeded the 95th percentile.

### Known-signal simulation

We simulated clone counts with known selection in three lines per replicate that copy SA1035, SA535 and SA609 in passage times, clone numbers, t0 composition and cell totals. True selection was scaled to the selection that the data-only twin estimated on the real lines, and counts were Dirichlet-multinomial with φ = 10. Prior scores correlated with true selection at a nominal r of 0, 0.5, 0.9 or 1, and a tied score coarsened the r = 0.9 score to the group sizes of the real deposited-background scores. τ, φ and α were chosen on the two other simulated lines of each replicate with the code of the main analysis. One α can transfer between simulated lines, while on the real lines α changed sign between folds, so the simulation is the best case for transfer. The primary setting was run with the optimiser of the main analysis, and the plan fixed this run as the main result. Of the 34 replicates run with both solvers, the original optimiser completed every forecast in 33, and these enter its results. We also ran 200 replicates with a faster batched Newton solver as an approximation (S17 Table). Its checks on the real data are in S4 Text. Other settings used the batched solver with 60 replicates each, fewer than the 100 planned, because of computing cost, and the score-coarsening analysis used 100. We report the mean paired difference from persistence and from the data-only twin with a 95% interval over replicates, and the share of replicates in which the method was better with a Wilson interval. We fixed in advance that a gain is detected if the interval excludes zero in the favourable direction and detected reliably in a single data set if the share is at least 80%. Generators, settings and seeds are in S4 Text.

### Comparator methods

Persistence forecasts the observed fractions at the origin. The fitClone-style fit applied the selection model of fitClone [5] to the t0 and t1 counts of the held-out line, with a multinomial likelihood and a Laplace approximation and without a diffusion term. The CN-only model is a reduced-scale reimplementation of the estimator of KafiKang and Skums [10] with a neural spline flow [40,41]. Comparators from t1 were persistence at t1, an early trend from t0 to t1 and the fitted models restarted at the observed t1 fractions. The origin-restricted roster kept the scored clones with cells at or before the origin, and origin-specific profiles were rebuilt from those cells (S4 Text).

### Reproduction of the source study

The reproduction of Victori et al. (eight encodings, chance levels and the PARTNER rerun) is described in S4 Text, and its detailed results are in S1 Text. The patient settings of Victori et al. are not public, so we rebuilt them from the published description (S4 Text). Our results therefore test this rebuild, not the source model as its authors ran it.

### Search for an independent cohort

A cohort was eligible if it was openly downloadable (at most about 50 GB) with clone-level copy number and clone counts at three or more time points from other donors (S30 Table). The closest cohort, from Williams et al. [42], needs a login and comes from ovarian cancer, with clone frequencies from cell-free DNA.

### Comparison with the official BMA engine

We ran the official engine (github.com/hallba/BioModelAnalyzer, commit 1bbb903, command-line version) in simulation mode from the same 64 initial states and, for the 249 primary conditions, in stability-proof mode [25]. Each condition used one modified copy of the deposited model. Agreement required identical attractors in all 64 runs, or an identical integer readout from the proof or, where the proof gave a range, our readout inside that range.

### Evaluation metrics and statistical analysis

The observed change was log(f_T_ + 10^−3^) − log(f_t0_ + 10^−3^). Ranking was measured by Spearman ρ with average ranks for ties after rounding predictions to four decimals. ρ was undefined when all predictions or all observed changes were tied and was not evaluated with fewer than three clones. TVD = ½ Σ|predicted − observed|. The log score was the Dirichlet-multinomial posterior predictive log-likelihood of the observed counts for the updating twin and the multinomial log-likelihood for point forecasts. Bootstrap intervals are percentile intervals. Refitting the twin on resampled counts shifts the fit, so these intervals can be off-centre. Where they missed the point estimate, tables mark the value with a superscript a, and the interval-check sheet of S13 Table gives the basic interval for every comparison. A difference is called clear only when both intervals exclude zero on the same side. Forecasts from overlapping origins of one line are not independent. Cell-bootstrap intervals and the cell-sampling floor include cell sampling only. They leave out variation between passages and mice, which one series per arm cannot measure. The overdispersion chosen for forecasting (φ = 3 to 10) implies 28 to 76 times the cell-sampling variance at 300 cells, and the φ fitted to the treated passages (112 and 268) about 2 to 4 times. So in this paper a “clear” difference means one beyond cell-sampling noise, not beyond passage noise. We made no correction for multiple comparisons. The few positive findings (ρ = 0.67 for the DNA-damage burden in SA1035, the SA1035 UTTT calls and the SA609 branch point) are therefore exploratory. With three lines, a result in the same direction in all three has a one-sided sign-test p of 0.125, so agreement across lines is descriptive. Coverage and the interval score are defined in S4 Text. The sensitivity of ρ to rounding, the power of the rank test and smaller checks are in S35 Table, S22 Fig and S36 Table. Computations used NumPy, SciPy and Matplotlib [43–45].

### Ethics statement

This study used only public de-identified data. Patient single-cell DNA came from Kim et al. [3], who report that tissue was obtained in the PROMIX trial (NCT00957125) “in collaboration with Dr. Theodoros Foukakis at the Karolinska University Hospital and Internal Review Board (IRB) approval at the University of Texas MD Anderson Cancer Center and Karolinska University Hospital”. They state: “All patients were enrolled under informed consent.” Kim et al. report informed consent but do not state whether it was written. Xenograft data came from Salehi et al. [5] and Kabeer et al. [33]. Salehi et al. report that the Ethics Committees at the University of British Columbia approved all experiments using human material. Patient samples were collected after informed consent under tumour tissue repository protocol TTR-H06-00289. They were transplanted into mice under animal resource centre bioethics protocol A19-0298-A001, approved by the animal care committee (University of British Columbia BC Cancer Research Ethics Board H20-00170). No new human or animal data were generated in this study. We used only de-identified data deposited for open reuse by the source studies and accessed no identifying information; in our assessment the study posed no added risk to individual privacy.

### Use of AI tools

Claude Code (Anthropic; Claude Opus 5.5 and Claude Fable 5.2, used from 13 November to 26 December 2026) was used to write the analysis code, to run the analyses, to build the figures, to draft and revise the text of the manuscript and its supporting files, and to review drafts of the manuscript before submission. Every number in the text, tables and figures was regenerated by script from the saved result files and checked against them, every figure was rebuilt from saved result tables and inspected, and every reference was checked against its DOI record. The research idea, the study design, the direction of the work and the interpretation of the results are the intellectual contribution of the authors. The authors reviewed all outputs and take full responsibility for the content of this article.

### Data and code availability

All input data are public. They are Supplementary Table 2 of Salehi et al. [5], the repository github.com/molonc/drug_resistant_material at commit 76efbc5 [33], including the per-cell copy-number files of SA1035 and SA535, Data S1 and the supplementary tables and data files of Victori et al. [26], NCBI Sequence Read Archive (SRA) SRP114962 [3] and the IntOGen driver compendium (release 2024.09.20) [35]. Derived tables and the source data of every plotted value are provided as Supporting information. All code, saved model weights, run records with seeds and commit hashes, the input files with their checksums, the model condition files of the engine comparison, per-origin predictions, all result files, a map from each figure to its output files, an environment file and exact run commands are in the code and data archive. In a clean environment built from its environment file the archive regenerated the 21 key values listed in S4 Text (clone numbers, distinct scores, rank correlations and last-passage TVDs), Tables 3 to 5 with their bootstrap intervals, the chosen hyperparameters and Figs 2, 4 and 5. The code is released under the MIT licence (LICENSE file in the archive). Until the archive is deposited on Zenodo, it is available from the authors on request.

## Supporting information

**S1 Text. Additional results.** Detail of the context grid, silent settings and patient control, static and updating forecasts, alternative readouts, drug-holiday counts, the known-signal simulation, the reproduction of the source study and origin timing.

**S2 Text. Analysis plan with all dated amendments.** The plan and its amendments, with the date and commit hash of each section.

**S3 Text. Exploratory patient analysis.** Data, copy-number calling, quality control, clone calling, eligibility and per-patient results for the patients of Kim et al. 2018.

**S4 Text. Supplementary methods.** Full settings of the network simulation, the mapping variants, the layer analysis and matched patient control, the reproduction of the source study, the learned network, the full model and its ABC noise model, the updating twin, the drug-holiday forecast, the known-signal simulation and the evaluation metrics.

**S1 Fig. Clone-label verification.** Cell counts per clone and passage in the copy-number source against Supplementary Table 2 of Salehi et al. (log axes, 0.5 added). Treated series match exactly; the six untreated SA609 entries that differ are numbered.

**S2 Fig. Clone inputs and network readouts.** (a) Copy-number setting of the 68 nodes changed in at least one of the 24 clones, on the node-setting scale of Fig 2. (b) Proliferation and CellDeath per clone in the deposited background, untreated and with Carboplatin = 4 (means over attractors).

**S3 Fig. Ranking metrics by method.** Spearman ρ (a) and Kendall τ-b* (b) between each method’s clone score and the observed change from t0 to T, with clones absent at T tied (so SA609 deposited is −1.0 here and −0.87 in Fig 2a). The ridge model regresses observed change on node copy number. u, undefined (hatched).

**S4 Fig. Context grid in detail*.** (a) Spearman ρ for every background, mapping rule and line (u, undefined, hatched). (b) Share of clones with untreated Proliferation above 0, with counts. GF max, growth factors at maximum.

**S5 Fig. Layers and drug level*.** (a) Share of nodes per layer whose treated readout differs between clones, deposited (filled) and MDA-MB-468 (open) backgrounds, with node counts per layer under each label (S7 Table). (b) Distinct scores by Carboplatin level for three backgrounds (filled deposited, open MDA-MB-468, half-filled p53 off), one panel per line, offset horizontally by background; dash-dot line, three distinct scores. Lines: SA1035 wine circle, SA535 green square, SA609 vermillion triangle.

**S6 Fig. Learned edge weights.** (a) Held-out ρ of the learned network, the untrained relaxed network, 50 refits with shuffled labels (dots) and the starting abundance rank; the strip counts undefined refits. (b) Learned edge weights (log2) per held-out line; dashed lines ±12%.

**S7 Fig. CN-only model on held-out simulated tumours.** (a) R² of the posterior mean and (b) 95% interval coverage per chromosome arm (nominal level dashed). (c) Within-tumour Spearman ρ over 1,000 simulated tumours (median dashed).

**S8 Fig. Learned network with other losses and in-sample*.** Held-out ρ with a Pearson loss, and in-sample ρ with the pairwise or Pearson loss at λ = 0.001 and 1. u, undefined (hatched).

**S9 Fig. Forecast trajectories for all scored clones.** Static full model (line) with 50% and 90% predictive bands, persistence (magenta dashed) and observed fractions (points).

**S10 Fig. Predictive uncertainty of the static full model by line and horizon*.** 50% (a) and 90% (b) interval coverage and 90% interval score (c) for the full model and persistence (magenta squares); dotted lines, nominal coverage.

**S11 Fig. Simulation-based calibration of the ABC noise model*.** Rank of the true parameter among 1,000 accepted draws over 100 synthetic data sets for the selection scale m (a), selection noise σ (b) and drift size N_e_ (c); dashed line, uniform expectation; band, 99% binomial range.

**S12 Fig. Updating twin with narrower grids (τ up to 1.6, φ from 10, |α| up to 1)*.** Next-passage TVD (a) and summed log score (b) of each method minus persistence, with 95% cell-bootstrap intervals; arrows mark the better direction.

**S13 Fig. Updating twin calibration* (wide grids).** Coverage of 90% predictive intervals (a) and log score per cell (b) for every forecast, spread within each method in forecast order; dotted line, nominal 0.9. Filled, deposited score; open, MDA-MB-468 score.

**S14 Fig. Known-signal simulation under other settings*.** Mean paired difference between the r = 0.9 twin and the data-only twin in next-passage TVD (a) and summed log score (b) when true selection is multiplied by k (axis not to scale), and in next-passage TVD under other cell totals, overdispersion and two misspecified generators (c); 95% intervals over 60 replicates.

**S15 Fig. Score coarsening and alignment in the known-signal simulation*.** Scores with nominal r from 0.5 to 1 coarsened into 2, 3 or 5 groups or untied, by bin of realised correlation (100 replicates, batched solver): (a) mean paired difference in next-passage TVD against the data-only twin and (b) share of replicates better with Wilson 95% intervals; dashed line, 80% rule; dotted, 50%.

**S16 Fig. Audits of inputs, implementation and fidelity*.** (a) Share of labelled cells from passages before, at or after t0 (segments under 10% unlabelled). (b) Official BMA engine against our simulator: identical attractors in 858 of 858 conditions (609 added post hoc). The stability proof gave a single readout equal to ours in 170 of 201 Victori et al. Table S3 conditions and 47 of 48 clone conditions, and a range containing our readout in the other 31 and 1; it was not run for the other sets (S19 Table). (c) Published outputs of Victori et al. reproduced by our simulation, with Carboplatin and PARTNER-input rows counted apart and Data File 2 values for the best of eight encodings; dotted ticks, label-permutation chance; solid tick, published PARTNER accuracy.

**S17 Fig. Specification checks*.** (a) Victori et al. Table S3 rows reproduced (red), not reproduced (open) or not evaluable (hatched) by our simulator, the official simulation and the official stability proof. (b) Directional DNA-damage checks; “Ceiling” marks a reference already at the maximum level.

**S18 Fig. Forecast-origin audit per clone*.** Share of cells with each clone label from passages before, at or after t0 in SA1035 (a), SA535 (b) and SA609 (c), over all branches, with cell numbers above the bars (SA609 clone A is R in the source).

**S19 Fig. Untreated arms and pre-treatment origin*.** (a) Treated-minus-untreated change in score against the same change in observed slope per clone, deposited (filled, inside) and MDA-MB-468 (open ring) backgrounds. (b) Last-passage TVD of forecasts from the untreated parent passage, with persistence from t0 (magenta dashed).

**S20 Fig. Patient data from an exploratory analysis under a different regimen.** Kim et al. 2018 (epirubicin and docetaxel, then with bevacizumab). (a) Copy number of every cell of the two eligible patients by biopsy, with cell class and clone strips (unassigned cells hatched grey). (b) Clone fractions. (c) Score of the full model fitted on the xenograft lines against the observed log fraction change between biopsies; clones were found from pooled cells, so the ranking is retrospective.

**S21 Fig. Patient clustering sensitivity (pooled roster)*.** Spearman ρ (a) and follow-up TVD (b) of the full model and the comparator (starting abundance rank in a, persistence in b) at clustering cuts 0.20, 0.30 (primary) and 0.40; the strip marks undefined or two-clone comparisons.

**S22 Fig. Sample size and numerical sensitivity*.** (a) Power of the one-sided Spearman permutation test (5% level) for true ρ = 0.5 and 0.7 with 3, 10 and 11 clones (20,000 samples per setting); with 3 clones no value is significant. (b) Spearman ρ at the primary setting (marker) and its range over 16 combinations of rounding and fraction offset; u, undefined.

**S1 Table. Tests, criteria, outcomes and when each was specified. S2 Table. Gene-to-node map** with IntOGen driver status of each gene.

**S3 Table. Network interpretation audit*.** The node that stands for cisplatin, its range, inputs and target, and the source-model readouts we tried to reproduce, with platinum-containing conditions listed separately.

**S4 Table. Per-clone predictions and observations** for the 24 scored clones and all methods, with the published fitClone coefficients (secondary endpoint).

**S5 Table. Shared-origin comparison\*** with rank metrics and reasons when undefined.

**S6 Table. Context grid\*** with distinct scores, ρ and whether clones proliferate untreated for every background, mapping rule and line, the within-line permutation null that keeps ties, the summary per line and the Proliferation, CellDeath and score of every clone untreated and with Carboplatin = 4 in every context.

**S7 Table. Layer analysis, silent settings and matched patient control*.** Layer shares, silent settings per line and background with their causes, a worked example for one node, the MDA-MB-468 nodes in the PDX clones, node differences between patient backgrounds and between clones, and the patient subsampling.

**S8 Table. Control ladder\*** for every step and Carboplatin level, including the MDA-MB-468 background and the copy-number-only patient settings.

**S9 Table. Same-origin main comparison at full precision\***, with cell-bootstrap intervals of the t1 restarts.

**S10 Table. Unrounded score ranges\*** per method and line, with distinct values at two and four decimals and at full precision.

**S11 Table. Forecast metrics\*** with bootstrap intervals, log scores, the constant-selection ceiling and Kendall τ-b.

**S12 Table. Coverage, interval width and interval score by line and horizon*.**

**S13 Table. Updating twin\*** forecasts, hyperparameters, line-level bootstrap intervals (percentile and basic), interval widths, the SA609 log score by origin, a check that identical models give identical forecasts, TVD-chosen hyperparameters, the Monte Carlo error and the oracle-prior bound at the chosen and the smallest τ, for the wide (main) and narrower grids.

**S14 Table. Alternative network readouts*.** Readout values per clone, resolution and association per line, chosen readouts and hyperparameters per fold and every held-out comparison with the same random draws and bootstrap intervals.

**S15 Table. Treated versus drug-holiday forecast\*** for every branch point, method and arm, with clone counts, sign agreement, rank correlation and composition error of each arm against persistence.

**S16 Table. Contrast error of the drug-holiday forecasts per branch point\*** for every branch point and method with the fitted α and with α = +1, with bootstrap intervals, classes, sign agreement, permutation nulls, the cell-sampling floor and the passage-level floor at the fold φ, at φ = 3 to 300 and at the φ fitted to all passages.

**S17 Table. Known-signal simulation*.** Paired differences, shares of replicates that improve, realised correlations, chosen hyperparameters, solver checks and simulated against real gaps to persistence.

**S18 Table. Score coarsening and alignment in the known-signal simulation*.** Paired effects and shares of replicates that improve for every combination of nominal r and coarsening, and within bins of realised correlation.

**S19 Table. Official engine comparison** for all 858 conditions: the 249 primary conditions (201 specification rows and 48 clone conditions) with the stability-proof readouts, and the 609 conditions added post hoc*.

**S20 Table. Reproduction of Victori et al. Data Files 2 and 3*.**

**S21 Table. Reproduction check of the source study\*** with the eight encodings, chance levels and the PARTNER responder calls on 38 patients and on the 12 non-responders named in Victori et al. Table S4, a different set from the 13 patients of Victori et al. Data File 2.

**S22 Table. Specification audit\*** of all 201 rows of Victori et al. Table S3, with the breakdown by drug group and cause.

**S23 Table. Forecast-origin audit\*** with the time scope of every input and cells per clone by passage relative to t0.

**S24 Table. Split table\*** listing every fitted step for every held-out line and the data it used.

**S25 Table. Fitting settings*.**

**S26 Table. Leakage checks\*** on saved run records and code.

**S27 Table. Origin-restricted clone roster*.** Roster at every origin under both rules, the rerun of the updating twin and the forecasts from the untreated parent passage.

**S28 Table. Untreated arms and pre-treatment origin*.** Per-clone untreated and treated scores and slopes, forecasts from the untreated parent passage, and the rank correlation of the untreated score with change in each untreated series.

**S29 Table. Origin-specific clone profiles\*** for SA1035 and SA535: validity check against the published profiles, cells and scores per origin and the rerun of the updating twin.

**S30 Table. Screen for an independent validation cohort\*** with donor independence, treatment, time points with clone counts, clone copy number, access, size and eligibility for every candidate.

**S31 Table. Patient eligibility and evaluability*.** OP, surgical sample.

**S32 Table. Clone roster of the patients fixed before treatment*.** OP, surgical sample.

**S33 Table. Patient correlations with missing-value reasons*.** OP, surgical sample.

**S34 Table. Data provenance** with sources, versions, SHA-256 checksums and the checksum file in the archive.

**S35 Table. Rounding and offset sensitivity* of every ρ.**

**S36 Table. Smaller checks*:** single-node readouts (−CellDeath, −DNA_damage and others), relaxed-network convergence and ABC calibration.

